# Engineering mRNA Lipoplexes to Enhance Cancer Vaccine Immunogenicity and Efficacy

**DOI:** 10.64898/2026.12.04.770844

**Authors:** Dillon O’Neill, Yi-Kan Pan, Garima Dwivedi, Taigh Anderson, Theerapat Phoka, Mohamad-Gabriel Alameh

## Abstract

Efficient mRNA cancer vaccines depend on efficient delivery and the quality and magnitude of the immune response. Here, we screened cationic mRNA lipoplexes (LPXs) and examined how lipid composition, nucleoside modification, and immunomodulatory supplementation influence vaccine responses and therapeutic efficacy. We identified didodecyldimethylammonium bromide (DDAB) based LPXs as a promising alternative to DOTMA formulations. Incorporation of 18:1 phosphatidylserine (PS) improved in vitro mRNA expression and retention of functional activity during storage at 4 °C. Using this novel platform, we systematically investigated how mRNA nucleoside modification and immunomodulatory supplementation with IL-12 mRNA and cGAMP shape antigen-specific CD8⁺ T-cell responses. Unmodified mRNA promoted greater early CD8⁺ T-cell expansion and granzyme B expression, whereas N1-methylpseudouridine-modified mRNA favored memory precursor differentiation. IL-12 mRNA supplementation enhanced IL-2⁺ and TNF-α⁺ CD8⁺ T-cell responses, demonstrating that vaccine composition independently influences the magnitude and phenotype of the immune response. Importantly, combining modified antigen-encoding mRNA, IL-12 mRNA, and cGAMP achieved the most durable tumor control in a therapeutic B16F0-OVA melanoma model, with two of six mice remaining tumor-free at day 42. Together, these findings establish a modular LPX engineering strategy that integrates lipid optimization, nucleoside chemistry, and immunomodulation to tailor CD8⁺ T-cell immunity for therapeutic cancer vaccination.

## 1. Introduction

Cancer is one of the leading causes of mortality worldwide with 1 in 6 deaths^1^ attributed to cancer malignancies. Traditional treatment options, such as radiation, chemotherapy, and surgery ^l^ are inefficient at curing the underlying disease, and are associated with significant damage and toxicity to healthy tissues^2,3^. Therapeutic vaccination aimed at training the immune system to recognize and fight cancer cells through the adjuvanted delivery of tumor associated antigen (TAA), neo-epitope (NE), or a combination of both have seen a renewed interest following positive clinical data from BioNTech (BNT) and Moderna^4–8^. In these trials, unmodified or nucleoside modified mRNA encoding for the target antigen was delivered using lipid-based systems such as lipoplexes (LPX) or lipid nanoparticles (LNPs).

LPXs are liposome-based nucleic acid delivery systems formed through electrostatic complexation of negatively charged nucleic acids (e.g., mRNA) with pre-formed liposomes composed of cationic (e.g., DOTMA), and neutral, or zwitterionic helper lipids such as cholesterol, or phospholipids (e.g., DOPE). Unlike LNPs which are canonical four component systems comprising a synthetic ionizable lipid, a helper lipid, a sterol and a polyethylene glycol (PEG)-lipid, and encapsulate nucleic acids within a lipid-rich internal structure^9^, conventional LPXs exhibit either a uni- or a multilamellar architectures characterized by nucleic acid deposited on the surface or alternating (sandwiched) between lipid bilayers. Both LPX and LNP structural features, size and surface charge are governed by lipid composition, lipid-to-nucleic acid charge ratio, and manufacturing parameters^10, 11^.

LPXs and LNPs elicited strong immune T helper 1 biased immune responses in pre- and clinical trials^12–14^, with both the attributes of the mRNA encoding antigen (e.g., nucleoside modification, capping efficiency, purity, integrity, structure and composition), and the nature of the lipid excipients responsible for adjuvant activity^14–20^. For instance, ionizable lipids used in the formulation of LNPs are highly immunogenic and elicit dose-dependent induction of pro-inflammatory cytokines such as interleukin 6 (IL-6), and type I interferons^21,22^, while the adjuvanticity of LPXs is ascribed to the unmodified nucleosides used in the manufacturing of the antigen encoding mRNA^23,24^. Despite their efficacy against infectious diseases^25^, and promising results in cancer clinical trials^26^, recurrent and frequent vaccination is required to sustain immune responses, and to generate sufficient antigen-specific CD8^+^ T-cell responses^27–29^. As such there is a need to improve the adjuvanticity, or the capacity of these delivery systems to induce an inflammatory profile ideal for antitumor immunity^30^ while balancing reactogenicity as evidenced by significant differences in the administered doses to achieve anti-cancer effects between trials using modified *versus* unmodified mRNA, and the number, nature and magnitude of recorded adverse events. Moreover, the magnitude, functionality and durability of antigen-specific CD8⁺ T-cell responses remain important determinants of therapeutic efficacy. Strategies that enhance antigen presentation, promote cytotoxic T-cell differentiation and establish durable immunological memory without exacerbating systemic inflammation could therefore improve the therapeutic potential of mRNA vaccines³⁰. Such approaches are particularly relevant for LPX-based platforms, in which the contributions of lipid composition, mRNA nucleoside modification and additional immunostimulatory agents to vaccine performance remain incompletely understood.

Several strategies have been explored to improve the immunogenicity of mRNA vaccines, including optimization of lipid composition, antigen design, mRNA sequence and nucleoside modification, as well as the supplementation with other immunomodulators, or adjuvants. Among these, Stimulator of Interferon Genes (STING) pathway has emerged as a promising approach to enhance anti-tumor immunity. STING agonists, including cyclic GMP–AMP (cGAMP), showed promising results in clinical trials^31–38^ and have recently been used with lipid nanoparticles^39–43^ to improve anti-cancer immune responses. We, and others^44,45^, have shown that co-administration of interleukin 12 (IL-12)^46^ or interleukin 27 (IL-27)^47^ enhanced CD8^+^ T cell expansion and effector function and expanded circulating, effector, and tissue-resident memory CD8^+^ T cell responses following intramuscular vaccination.

In this study, we hypothesized that systemic optimization of LPX composition, combined with mRNA nucleoside modification and immunomodulatory adjuvants would improve the immunogenicity and therapeutic efficacy of mRNA cancer vaccines. We developed and optimized liposomal formulations for mRNA delivery and expression in antigen-presenting cells and benchmarked their performance against a reference LPX formulation representative of those investigated clinically. Using ovalbumin (OVA) as a model antigen, we systematically evaluated the effects of unmodified and nucleoside-modified mRNA, co-delivery of IL-12-encoding mRNA and supplementation with the STING agonist cGAMP on vaccine-induced immune responses. Finally, we assessed the capacity of these formulations to induce antigen-specific cellular immunity and control tumor progression in the B16F0-OVA melanoma model. This approach aimed to define how LPX formulation parameters and complementary immunostimulatory strategies can be integrated to improve the potency of therapeutic mRNA cancer vaccines.

## 2. Materials and Methods

### 2.1 mRNA production

mRNA encoding codon optimized sequences of the firefly luciferase (FLuc), enhanced green fluorescent protein (eGFP), or the mRNA encoded ovalbumin (OVA) were purchased from RNA technologies (Montreal, Canada). The preclinical grade mRNA was produced through co-transcriptional capping using the 3’OMe CleanCap analogue AG, in the presence of N1 methylpseudouridine, ribonucleotide phosphates (rNTPs), and a T7 polymerase. Unmodified mRNA was prepared by replacing the N1 methylpseudouridine with uridine. The reaction was performed using an in-house optimized buffer proprietary to RNA technologies. The DNA template was digested, and the mRNA product underwent purification and buffer exchange. The concentration, integrity, and purity of the final product was assessed using spectrophotometry, capillary gel electrophoresis (CGE), and a semi-quantitative dot blot for dsRNA. Endotoxin content was measured using a chromogenic Limulus amebocyte lysate (LAL) assay; all assays were negative, and RNA integrity was above 90%.

### 2.2. Liposome preparation

Lipid stocks of 1,2-dioleoyl-sn-glycero-3-phosphoethanolamine (DOPE), Dimethyldioctadecylammonium (18:0 DDAB), 1,2-dioleoyl-sn-glycero-3-ethylphosphocholine (18:1 EPC), N-(2-hydroxyethyl)-N,N-dimethyl-2,3-bis(oleoyloxy)propan-1-aminium bromide (DORI), 1,2-dioleoyl-3-trimethylammonium-propane (18:1 TAP), 1’,3’-bis[1,2-dioleoyl-sn-glycero-3-phospho]-glycerol (18:1 Cardiolipin), 1’,3’-bis[1,2-dipalmitoleoyl-sn-glycero-3-phospho]-glycerol (16:1 Cardiolipin), 1,2-dipalmitoleoyl-sn-glycero-3-phosphoethanolamine (16:1 PE), 1,2-dioleoyl-sn-glycero-3-phospho-L-serine (18:1 PS), 1,2-dioleoyl-sn-glycero-3-phospho-(1’-rac-glycerol) (PG), and 1,2-dioleoyl-sn-glycero-3-phospho-L-serine (DOPS) and 1,2-di-O-octadecenyl-3-trimethylammonium propane (DOTMA) were prepared in ethanol, or ethanol-HCL as per **Table S1** and mixed at the desired molar ratio to obtain a total lipid concentration of 20 mM.

Liposomes were produced through microfluidic mixing of the lipid containing organic phase (lipid mixture at target molar concentration) with an aqueous phase at a 2:1 vol/vol ratio and a total flow rate of 1.5mL/min. in-house etched herringbone geometry was used for liposome preparation using an in-house mixer made of two Harvard Apparatus syringe pumps (H 70-3005). Liposomes were immediately diluted 25X into a 10 kDa MWCO Amicon Ultra-15™ (UFC901096) filter unit, centrifuged at 4000 g for 30 min, and buffer exchanged to achieve a final dilution greater than 40X. Liposomes containing the STING agonist 2’3’cGAMP (MilliporeSigma, 5.31889.0001) were prepared at a total lipid concentration of 12 mM, and a nitrogen to phosphate ratio (N/P) of 10. The cGAMP working solution was prepared at 0.323 mg/mL in 25 mM sodium acetate buffer (pH 4.00). All liposomes were stored at 4 °C and used within 3 months of preparation, except cGAMP-containing liposomes which were used within 1 week.

### 2.3 Lipoplex (LPX) preparation

To prepare the liposome-mRNA complexes, or lipoplexes (LPX), preformed liposomes were diluted to a final cationic lipid concentration of 1.2 mM in 0.1 PBS (Roche, 11666789001). mRNA encoding the target protein was diluted to 0.6 mg/mL with water and 1.5 M NaCl (Invitrogen, 3094011) to give a final NaCl concentration of 300 mM. The diluted lipid and nucleic acid working solutions were rapidly mixed at a 1:1 vol/vol ratio by pipetting to achieve a final NaCl concentration of 150 mM and an N/P ratio of 0.65 calculated as the molar ratio of cationic lipid nitrogen to mRNA phosphate assuming an average nucleotide molecular weight of 324.6 g/mol.

### 2.4 Lipid quantitation using High Pressure Liquid Chromatography-Charged Aerosol Detector (HPLC-CAD)

A Thermo Fisher Vanquish Flex UHPLC system (Waltham, MA, USA) consisting of a binary pump, thermostatted split sampler equipped with a 25 µL loop, thermostatted column compartment, and charged aerosol detector. Samples were separated using a Phenomenex (Torrance, CA, USA) Gemini C6-Phenyl column (110Å, 3µm, 150 x 3.0 mm) at a flow rate of 0.5 mL/min and a column temperature of 50 °C. The sampler was set to 23°C and the injection volume was 5 µL. The CAD evaporation temperature was set to 50 °C using power function of 1, a data collection rate of 5 Hz and a filter of 5.0 s. Mobile phase A consisted of 50% Milli-Q water (Milli-Q filter system from Millipore (Burlington, MA, USA)), 50% methanol (A456-4), 0.1 % formic acid (v/v) (A117-60), and 10 mM ammonium formate (A115-50). Mobile phase B consisted of 25% acetonitrile (A998-4), 75% methanol, 0.1 % formic acid (v/v) and 10 mM ammonium formate. Separation was accomplished using a brief step-gradient with an initial 1-minute hold at 60% B, a 1-minute gradient from 60–90% B, a 9-minute hold at 90% B, a 0.5-minute gradient returning to 60% B, with a total elution time of 18-minutes.

A lipid-mix consisting of cationic lipids and DOPE was prepared in 75% isopropanol (A461-212), with calibration curves ranging from either 0.02 to 0.2 mg/ml or 0.04 to 0.4 mg/mL for cationic lipids and DOPE had a curve ranging from 0.07 to 0.7 mg/mL. Samples were diluted in 75% isopropanol to a lipid concentration in the range of the standard curve. Peak area of each lipid was used to interpolate lipid concentrations. For PS containing liposomes, separation was accomplished using a brief step-gradient with an initial 1-minute hold at 60% B, a 1-minute gradient from 60–80% B, a 13-minute hold at 80% B, a 1-minute gradient returning to 60% B, with a total elution time of 22-minutes.

A lipid-mix consisting of cationic lipids, 18:1 PS, and DOPE was prepared in 100% isopropanol (A461-212), with calibration curves ranging from either 0.01 mg/ml to 0.1 mg/ml for 18:1 PS and 0.03 mg/mL to 0.3 mg/mL for cationic lipids and DOPE. Samples were diluted in 75% isopropanol to a lipid concentration of in range of the standard curve. Peak area of each lipid was used to interpolate lipid concentrations.

### 2.5 cGAMP Quantification

Following removal of unencapsulated cGAMP by buffer exchange, encapsulated cGAMP was quantified via methanol:chloroform:water extraction. cGAMP Liposomes (10 μL) were diluted into 190 μL water, 80 μL methanol, and 300 μL chloroform giving a final methanol:chloroform:water ratio of 4:15:10 (vol/vol/vol). The mixture was vortexed for 30 seconds and centrifuged at 10,000 G for 2 minutes to separate the phases. The upper aqueous phase was removed, and its absorbance measured at 256 nm on the NanoDrop One spectrophotometer. The cGAMP concentration was determined using the Beer-Lambert law:

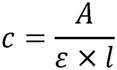

where *c* is the molar concentration, *A* the absorbance at 256 nm, *ε* the molar extinction coefficient of cGAMP (25,100 M⁻¹ cm⁻¹) and *l* the optical path length (1 cm). Concentrations were corrected for the dilution introduced during extraction.

### 2.6 Determination of liposome, and lipoplex size and surface charge by dynamic light scattering (DLS) and electrophoretic mobility (ELS)

Liposome size, and polydispersity index (PDI) were measured at room temperature using the Zetasizer Ultra Red (Malvern Panalytical) with the following settings: material refractive index of 1.45, absorbance of 0.01, dispersant viscosity of 0.8872 cP, refractive index of 1.33, and dielectric constant of 78.5. Liposomes were diluted into ultrapure water (Invitrogen, Catalog 10977-015) to achieve a particle count rate between 300 and 500 kcps using attenuator 7 in a disposable DTS0012 cuvette. The angle of detection used was backscatter with a fixed cell position of 4.64 mm. Data was analyzed using the General-Purpose model with normal resolution. For surface charge (ζ-potential) measurements, 10 µL of liposomal or LPX solution was diluted into 790 µL of 0.1× PBS in a DTS 1070 disposable capillary cell. A count rate between 300 and 500 kcps, and dielectric constant of 79 were used, and data analyzed in Auto mode at 150 mV, with a 60-second pause between runs.

### 2.7 Cell culture

H1299 cells were maintained in RPMI 1640 media (Gibco, 72400-047), supplemented with 10% Fetal Bovine Serum (Sigma Aldrich, 12306C). The OVA-secreting B16F0-OVA cell line was maintained in RPMI 1640 media (Gibco, 72400-047), supplemented with 10% Fetal Bovine Serum (Sigma Aldrich, 12306C), 10 mM HEPES, 1 mM sodium pyruvate (Gibco, 11360-070), 1X GlutaMAX (Gibco, 35050-061), 1X MEM nonessential amino acids (Sigma Aldrich, M7145), 55 μM β-mercaptoethanol (Gibco, 21985-023), 1X penicillin-streptomycin G (Gibco, 15140-122), and 400 μg/mL G418 (UPENN Cell Center).

### 2.8 Assessment of LPX efficacy and toxicity in vitro

For *in vitro* transfection, H1299-GFP expressing cells were seeded in white 96-well plates at a density of 1.2 × 10⁴ cells per well in 100 µL RPMI medium (10% FBS) and incubated at 37 °C with 5% CO₂ for 24 hours prior to transfection. Cells were then transfected with Fluc mRNA LPXs at 250, 500, 1000, or 2000 ng/well. Twenty-four hours post-transfection, 100 µL of in-house luciferin reagent was added directly to wells, and luciferase expression was measured immediately using a Tecan Spark plate reader.

For cell viability studies, media was removed 24 hours post transfection and 100 µL of PBS was added to each well. Two complementary tests were done. First GFP fluorescence was measured on a Tecan Spark plate reader (excitation 488 nm, emission 510 nm). Because H1299-GFP cells constitutively express GFP, GFP fluorescence was used as an indicator of cytotoxicity, reflecting both the number of cells remaining and their capacity for GFP expression. PrestoBlue was used to assess metabolic activity in the same wells. PrestoBlue reagent (10 µL; Thermo Fisher, P50201) was then added to the same wells and incubated at 37 °C for 10 min, and the signal measured at excitation 560 nm and emission 590 nm. Both readouts were expressed relative to untreated control cells.

### 2.9 Assessment of LPX biodistribution, immunogenicity, and potency in vivo

All *in vivo* procedures were conducted under protocols approved by the Institutional Animal Care and Use Committees (IACUC) of the University of Pennsylvania (UPenn), and the Children Hospital of Philadelphia (CHOP), and adhered to the “Guide for the Care and Use of Laboratory Animals”. mice were housed and cared for according to local, state, and federal policies in an Association for Assessment and Accreditation of Laboratory Animal Care International (AAA-LAC) accredited facility.

#### 2.9.1 Ex-vivo imaging of LPX distribution

Female, 6-week-old C57BL/6 mice were purchased from Jackson Laboratory and acclimatized for at least 7 days before experiments. mRNA-LPXs were diluted in 150 mM NaCL in water to a concentration ranging from 100 to 300 µg/mL mRNA, and intravenously (IV) administered at 20, 40 and 60 µg/ animal (1.05, 2.11, 3.16 mg/kg respectively). At 24 h post-injection, mice were intraperitoneally (IP) injected with 200 µL D-Luciferin (Abcam, ab145164) (16.67 mg/mL). Animals were euthanized after 10 minutes, and spleens harvested for *ex vivo* imaging. Bioluminescence imaging was performed using an IVIS Spectrum imaging system (Caliper Life Sciences).

#### 2.9.2 Splenocyte isolation

Spleens were harvested and homogenized between the frosted end of two glass microscopic slides into basal media (RPMI 1640 media (Corning, 10-041-CV) supplemented with 10% fetal bovine serum), filtered through 70 µm cell strainers, centrifuged at 1250 rpm (Thermo Fisher) for 5 minutes at 4 °C, supernatant discarded, and red blood cells lysed in 2 mL of ACK lysis buffer for 5 minutes at room temperature. The solution was then quenched with 40 mL PBS, centrifuged, and the pellet resuspended in 1 mL of complete RPMI-1640 media (Corning, 10-041-CV), supplemented with 10% fetal bovine serum, 1 mM sodium pyruvate, 1X MEM nonessential amino acids, 55 μM β-mercaptoethanol, 1X Vitamix (Gibco,11120-052), 1X MEM Amino acids (Sigma, M5550), and stored on ice and used within 2 hours.

#### 2.9.3 Assessment of antigen specific T cells by intracellular cytokine staining (ICS) and tetramer staining

For antigen specific T cells and ICS staining, 3 ×10^6^ splenocytes were stimulated with SIINFEKL peptide (2.5 µg/mL) (Genscript, RP10611) and OVA peptivator (Miltenyi Biotec, 130-099-771) in presence of anti-CD28 (1 μg/mL) (Biolegend, 102102), and anti-CD49 (1 μg/mL) (Biolegend, 103701) for 6 hours at 37 °C in 5% CO_2_. Unstimulated controls were treated with the same concentration of CD28, CD49, and DMSO in place of SIINFEKL peptide and OVA peptivator. A mixture of 0.2 μL of Golgi plug (Brefeldin A) (BD Biosciences, 51-2301KZ), 0.14 μL of Golgi stop (BD Biosciences, 51-2092KZ), and 1μL of CD107a (0.5 mg/mL) (BD Biosciences, 553793) was added to each sample one hour after stimulation with the peptide, or peptide pool, and cells were incubated for an additional 5 hours. Following stimulation, cells were washed with FACS buffer (1X PBS with 2% FBS (Gemini Bio, 900-108-HI)), stained with near-IR live/dead stain (Thermo Fisher, L34976, and Fc block (Biolegend, 156604) for 15 minutes at 4°C, and washed (2X) and fixed with BD Fix/Perm solution for 20 minutes at 4°C. Permeabilized cells were stained with a cocktail of antibodies (**Table S4)** for 30 minutes at 4°C, washed (2X) with 2mL of Perm/Wash buffer followed by a wash cycle using 2 mL of FACS buffer and fixed in 250μL 1% paraformaldehyde (FACS buffer with 4% Paraformaldehyde (Thermo Fisher, J19943-K2), and stored at 4 °C until flow cytometry. For tetramer staining, 3 ×10 ^6^ splenocytes harvested on days 13 and 20 were treated with Fc block (1:100 diluted in FACS buffer) for 15 minutes at 4 °C in dark. Cells were washed with FACS buffer and stained with 100µL MHC-I Tetramer against SIINFEKL (diluted 1:100 in FACS buffer) for 30 minutes at 4°C. Cells were washed and surface stained with staining mixture containing near-IR live/dead stain and antibodies (**Table S5)**. Cells were washed in FACS buffer, fixed in 1% paraformaldehyde (PFA) for 30 minutes at 4 °C, and washed in FACS buffer^13^. The gating strategy for tetramer-positive CD8 T cells is shown in **Figure S13**. The gating strategy for the polyfunctional analysis is shown in **Figure S14**.

#### 2.9.4 Assessment of APC activation with cGAMP LPXs

Female C57BL/6 mice were vaccinated with DDAB: DOPE (mol ratios of 40:60) or DOTMA: DOPE (mol ratios 20:80) LPXs containing 40 µg of Luc mRNA with the conditions listed in **Table S6**. Mice were sacrificed 24 hours later; spleens were harvested and processed as described above. Three million cells were treated with Fc Block (Biolegend, 156604) at 5 µg/mL for 15 minutes at 4 °C, washed, and stained with 100 µL staining mixture containing near IR live/dead stain (Invitrogen, L34976A) and antibodies (**Table S7)** for 30 minutes at 4 °C in the dark. Following staining, cells were washed twice, fixed with 100 µL fixation buffer, and stored at 4 °C until acquisition. The gating strategy is shown in **Figure S12**.

#### 2.9.5 Melanoma Therapeutic Tumor model

The right flanks of mice were shaved and 2 × 10^5^ B16F0-OVA cells in HBSS (Gibco, 14175-079) were injected subcutaneously into the right flank of female C57BL/6 mice. Mice were treated with 40 µg of mRNA-LPXs administered IV on days 4, 7, and 11 after tumor initiation (**Figure 6A**). Treatments groups are listed in **Table S2**. The growth of the tumor was monitored every 2 to 3 days for at least 40 days or until the tumor reached endpoint size. Tumor volumes were measured using a vernier caliper and calculated using the following equation *V* = (4 × 3.14 × *A* × *B*^2^)/3 where V is volume (mm^3^), A is the largest diameter (mm), and B is the smallest diameter (mm) (1). Mice were euthanized when the tumor volume exceeded 4000 (mm^3^) or ulcerated. Mice were monitored for body weight and general clinical condition at each tumor measurement^48^.

#### 2.9.6 Measurement of cytokines and chemokines from serum

Blood was collected from mice injected for tumor study (**Table S2)** 6 hours after the first immunization. Mice were anesthetized and blood was collected through the retroorbital route into SSD Microtainers (BD, 365967). Serum was separated from blood by incubating blood for 30 minutes at room temperature and centrifuging at 10,000 g for 5 minutes in an Eppendorf 5424 centrifuge. Serum was transferred into 1.5 mL microcentrifuge tubes (Thermo Scientific, 3451) and stored at −20°C. Serum samples were thawed on ice and diluted 1:1 with assay buffer and assayed for the following cytokines (IFN-γ, CXCL1 (KC), TNF-α, CCL2 (MCP-1), IL-12p70, CCL5 (RANTES), IL-1β, CXCL10 (IP-10), GM-CSF, IL-10, IFN-β, IFN-α, IL-6) using the LEGENDplex™ Mouse Anti-Virus Response Panel (13-plex) (Biolegend, 740622) following manufacturer’s instructions.

### 2.10 Graphics and Data analysis

All statistical analyses were performed in GraphPad Prism (version 10.2.2). In vitro transfection data were analysed by two-way ANOVA with Sidak’s multiple-comparisons test, restricted to pre-specified comparisons against the reference formulation indicated in each figure legend. In vivo bioluminescence data were analysed by two-way ANOVA (Figure 1C) or one-way ANOVA (Figure 2B) with Sidak’s multiple-comparisons test. Flow cytometry data were analysed by one-way ANOVA with Dunnett’s multiple-comparisons test against the reference formulation indicated in each figure legend. Significance is indicated as *P < 0.05, **P < 0.01, ***P < 0.001 and ****P < 0.0001. HPLC data were processed in Thermo Scientific Chromeleon 7 Chromatography Data System (version 7.3.2). Flow cytometry data were acquired on a BD FACSymphony A5 SE and analysed in FlowJo (v10.8.1). Schematics were created in BioRender.

**Figure 1.**
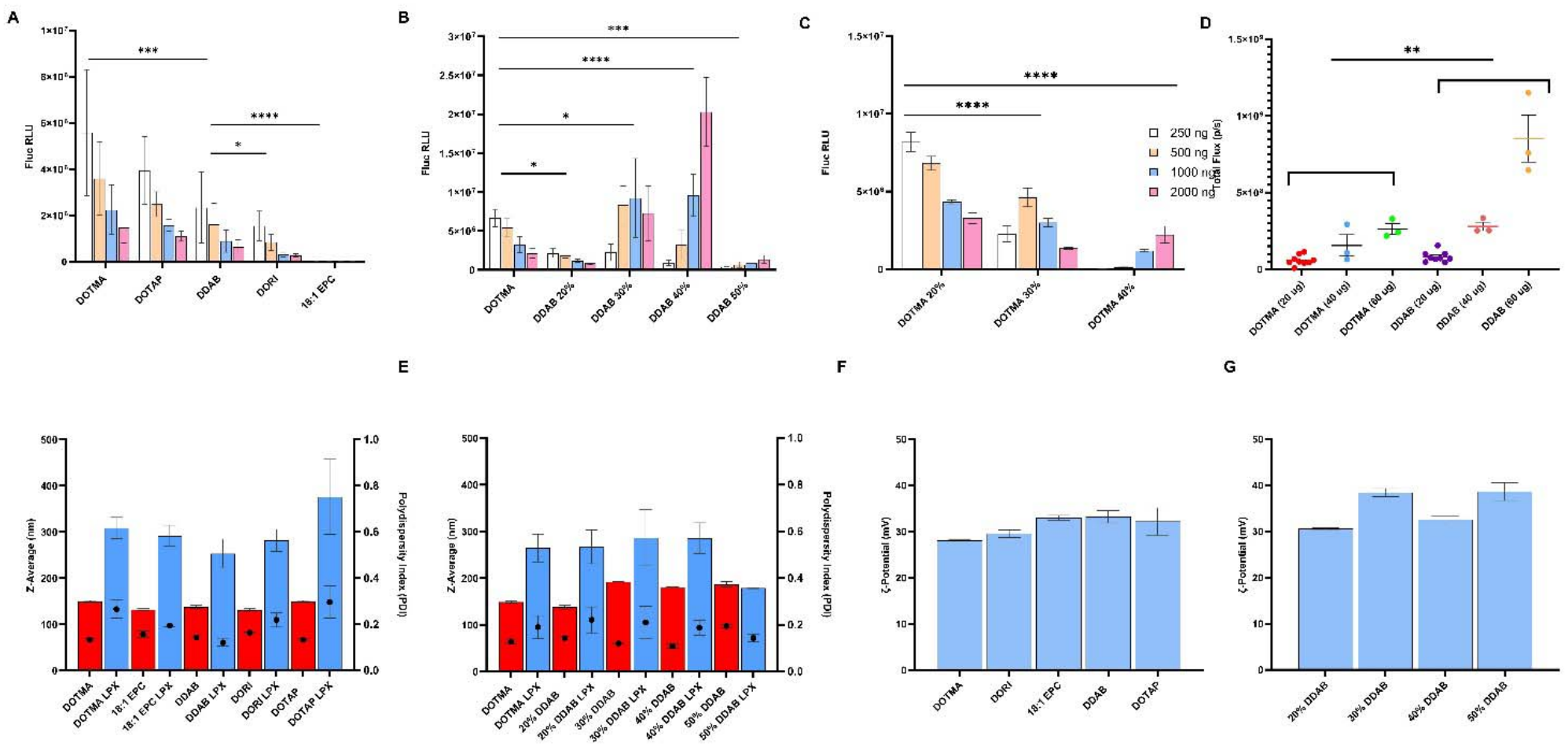
Screening of cationic lipids for improved LPX potency. (A) In vitro screening of LPXs formulated with different cationic lipids (DOTMA, DOTAP, DDAB, DORI, and 18:1 EPC) and DOPE at a fixed cationic lipid molar ratio of 20:80. H1299 cells were transfected with LPXs containing increasing doses of firefly luciferase (FLuc)-encoding mRNA (ng/well), and luciferase activity was measured 24 h after transfection. (B) Optimization of DDAB molar composition. H1299 cells were transfected with LPXs formulated at different DDAB molar ratios and increasing FLuc mRNA doses (ng/well). Luciferase activity was quantified 24 h after transfection. (C) In vivo comparison of splenic mRNA expression following intravenous administration of DOTMA (20:80) or optimized DDAB (40:60) LPXs containing 20, 40, or 60 µg firefly luciferase (FLuc)-encoding mRNA. C57BL/6 mice received LPXs by retro-orbital injection, and spleens were collected 24 h after administration for ex vivo bioluminescence imaging. Individual points represent individual mice, and horizontal bars indicate the mean ± SD. (D,E) Hydrodynamic diameter (blue bars, left axis) and polydispersity index (PDI; red bars, right axis) of the corresponding liposomes and mRNA-containing LPXs used in the initial cationic lipid screening (D) and DDAB formulation optimization (E). (F,G) Surface charge measurements of liposomes prepared with different cationic lipids (F) and DDAB molar compositions (G). Data is presented as mean ± SD. In vitro experiments were performed in three independent experiments, each containing 2–3 technical replicates. Statistical comparisons were performed by two-way ANOVA with Sidak’s multiple-comparisons test, restricted to pre-specified comparisons against the DOTMA reference (A) or the DDAB 40:60 formulation (B), and by two-way ANOVA (main effects model) for (C). Statistical significance is indicated as *P < 0.05, **P < 0.01, ***P < 0.001 and ****P < 0.0001.

**Figure 2.**
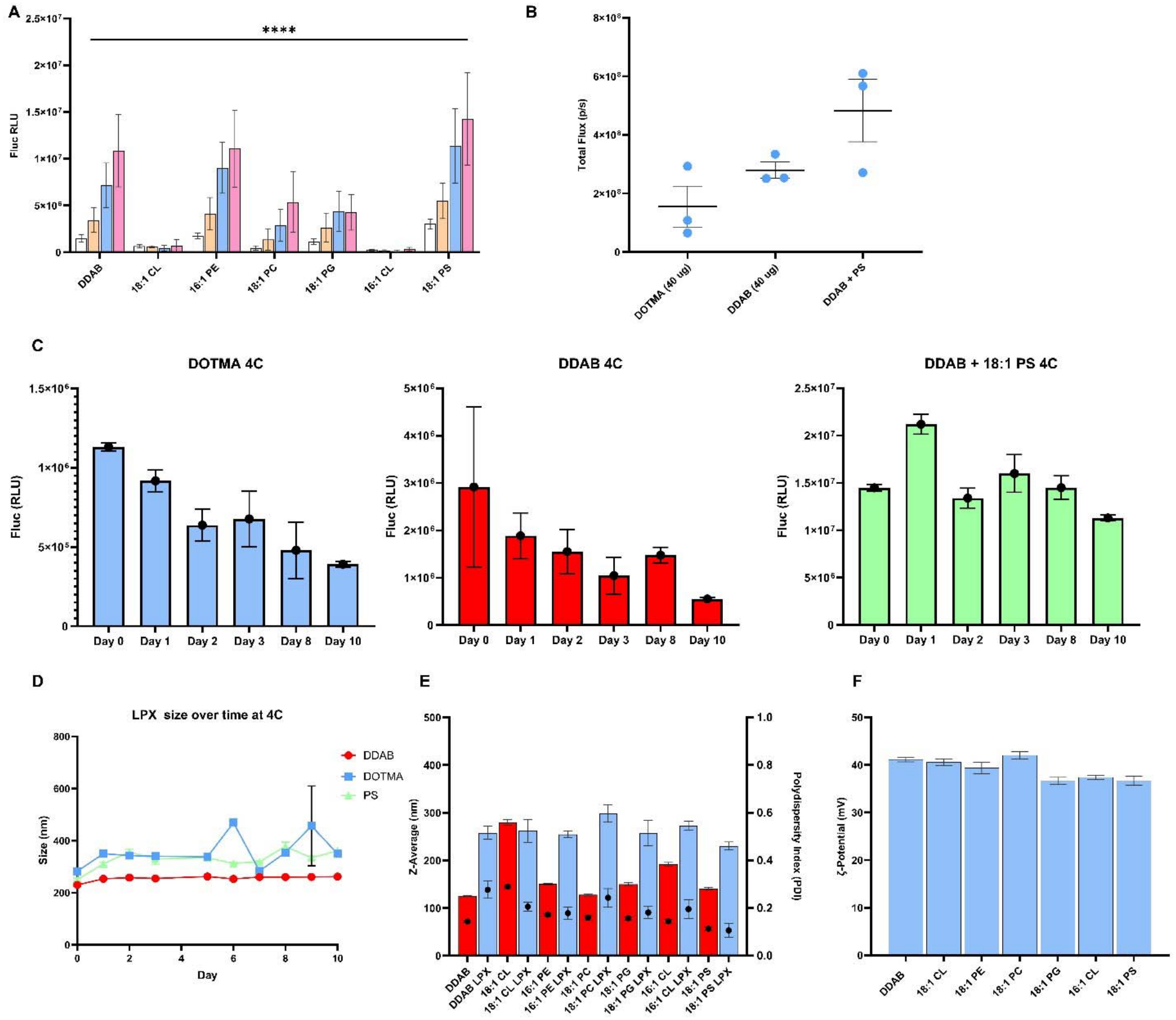
The phospholipids 18:1 PS increased FLuc expression in DDAB LPXs. (A) In vitro screening of DDAB-based lipoplexes (LPXs) incorporating different helper phospholipids at a DDAB:DOPE:phospholipid molar ratio of 40:50:10. H1299 cells were transfected with LPXs containing increasing doses of firefly luciferase (FLuc)-encoding mRNA (ng/well), and luciferase activity was measured 24 h after transfection. (B) In vivo evaluation of splenic FLuc expression following intravenous administration of 40 µg LPXs. Formulations included DDAB (40:60), DDAB-based LPXs incorporating 18:1 PS, and the DOTMA control. Spleens were collected 24 h after administration, and FLuc expression quantified ex vivo. (C) Functional stability of selected LPX formulations during storage at 4 °C for 10 days. (D) LPXs were sampled at the indicated time points and evaluated for FLuc expression in H1299 cells following transfection with 1,000 ng mRNA Changes in LPX hydrodynamic diameter during storage at 4 °C for 10 days, measured at the indicated time points. (E) Hydrodynamic diameter and polydispersity index of liposomes (Red bar) and their corresponding mRNA-containing LPXs (Blue bar) formulated with different helper phospholipids and 40:50:10 mol ratio. (F) Surface charge of liposomes prepared with different helper phospholipids of 40:50:10. Data are presented as mean ± SD. In vitro experiments were performed in three independent experiments, with 2–3 technical replicates per experiment. Each animal represents a dot in (C). Statistical comparisons were performed by two-way ANOVA with Sidak’s multiple-comparisons test against the DDAB (40:60) reference formulation (A), and by one-way ANOVA with Dunnett’s multiple-comparisons test (B). Statistical significance is indicated as *P < 0.05, **P < 0.01, ***P < 0.001 and ****P < 0.0001.

## 3. Results

### Liposome composition significantly improves lipoplex (LPX)-mediated mRNA expression in vitro and in vivo

To identify lipoplex (LPX) formulations with improved potency, we investigated the influence of cationic lipid identity and molar composition using a two-component platform comprising a cationic lipid and the helper lipid DOPE (**Figure S1**). A DOTMA reference formulation, manufactured as described by Kranz and colleagues^12^, served as the comparator throughout the manuscript. We initially screened DOTAP, DDAB, DORI, and 18:1 EPC at a fixed cationic lipid molar ratio of 20:80, selected based on preliminary experiments demonstrating improved expression relative to a 50:50 ratio (data not shown).

Luciferase expression varied substantially among formulations, with DOTMA-containing LPXs exhibiting the highest expression under the initial screening conditions (**Figure 1A**). Interestingly, luciferase expression decreased with increasing mRNA doses across all cationic lipids tested, particularly for formulations containing 20 mol % cationic lipids. To determine whether this reduction was associated with cytotoxicity, we evaluated cellular metabolic activity and GFP fluorescence in H1299 cells following LPX treatment. Neither assay revealed significant differences between treatment groups (**Figure S2A and B**), suggesting that reduced luciferase expression was not accompanied by detectable changes in these measures of cellular health. Among the alternative cationic lipids, DDAB produced the greatest luciferase expression (**Figure 1A**).

We next investigated whether modifying the DDAB molar ratio could further improve mRNA expression. DDAB-containing LPXs were formulated at molar ratios ranging from 20:80 to 50:50 and evaluated across the same mRNA dose range. Increasing the proportion of DDAB enhanced luciferase expression, with the 40:60 DDAB formulation exhibiting the highest expression (**Figure 1B**). Notably, LPXs containing 30 or 40 mol% DDAB exhibited significantly greater luciferase expression than the 20:80 DOTMA reference formulation in the indicated comparisons. The 40:60 formulation maintained increasing luciferase expression across the tested doses, whereas the 30:70 formulation showed a less consistent dose-dependent response.

To determine whether these compositional changes influenced particle characteristics, we measured the physicochemical properties of the liposomes before and after mRNA complexation. Liposomes hydrodynamic diameters increased around 80-150 nm following mRNA complexation, with average liposome hydrodynamic diameters pre-complexation ranging between 120 and 160 nm (**Figure 1D and E**). Liposome surface charge (ζ-potential) ranged between +25 and +30 mV (**Figure 1F and G**), whereas the resulting LPXs exhibited a negative ζ-potential between −40 and −50 mV (data not shown). High-performance liquid chromatography (HPLC) confirmed that the measured lipid compositions were consistent with the target molar ratios (**Figure S3A to E**).

To determine whether the improved mRNA expression observed in vitro translated into enhanced expression in vivo, mice received intravenous injections of the optimized DDAB (40:60) formulation, and splenic luciferase expression quantified 24 h after administration (**Figure 1C**). Both formulations exhibited dose-dependent increases in FLuc expression, with DDAB-containing LPXs producing significantly greater expression than the control.

In sum, these findings demonstrate that cationic lipid identity and molar composition influence LPX-mediated mRNA expression and identify an optimized DDAB formulation with improved *in vitro* potency and enhanced splenic reporter expression following systemic administration.

### Phosphatidylserine enhances the potency of DDAB-based LPXs

Following the identification of DDAB (40:60) as a lead LPX formulation, we investigated whether incorporating additional helper phospholipids could further improve mRNA expression (**Figure S1B**). DDAB-based LPXs were formulated with different phospholipids at varying molar ratios. Incorporation of 18:1 phosphatidylserine (PS) enhanced luciferase expression relative to the original DDAB formulation, with the magnitude of improvement dependent on phospholipid identity and molar composition (**Figure 2A**). Among the formulations tested, 18:1 PS-LPXs exhibited the greatest improvements in expression potency. In contrast, incorporation of other phospholipids, including phosphatidylcholine (PC), phosphatidylethanolamine (PE), and phosphatidylglycerol (PG), generally produced smaller improvements or reduced expression.

To characterize the effects of helper lipid incorporation on particle quality attributes, we measured the hydrodynamic diameter, polydispersity, and ζ-potential of the resulting liposomes and corresponding LPXs. Most liposomal formulations exhibited hydrodynamic diameters of approximately 120–190 nm with the 18:1 CL containing formulation approaching 300 nm in diameter (**Figure 2E**). Following mRNA complexation, LPX diameters increased similarly to the observed increase in **Figure 1D and E**, highlighting reproducibility across formulations. Liposome ζ-potential remained positive (+35 to 40 mV) irrespective of the helper lipid (**Figure 2F**). Notably, differences in particle size did not show an obvious relationship with luciferase expression across the formulations tested.

Based on the superior *in vitro* expression potency, LPX containing 18:1 PS was selected for further evaluation *in vivo*. The 18:1 PS-containing formulation exhibited the highest mean splenic FLuc expression among the formulations tested, although differences between treatment groups were not statistically significant (**Figure 2B**). These findings suggest that helper lipid incorporation can improve mRNA expression in vitro, but the observed improvements did not translate into statistically significant increases in splenic expression under the in vivo conditions evaluated.

Next, we assessed the stability of selected LPX formulations during storage at 4 °C for 10 days by monitoring particle size and potency. The 18:1 PS-containing formulation maintained relatively high luciferase expression throughout the storage period, whereas the original DDAB and DOTMA formulations exhibited greater reductions in expression at later time points (**Figure 2C**). Particle size measurements indicated that DDAB LPXs exhibited the smallest changes in hydrodynamic diameter, followed by 18:1 PS-containing LPXs, whereas DOTMA LPXs showed greater size variability during storage (**Figure 2D**). All formulations exhibited stable luciferase expression in the presence of 50% serum highlighting adequate mRNA protection from serum nucleases (**Figure S9**).

Together, these findings demonstrate that helper phospholipid identity and molar composition influence the expression potency and storage characteristics of DDAB-based LPXs. Incorporation of 18:1 PS improved mRNA expression in vitro, while 18:1 PS-containing LPXs exhibited favorable functional stability and a trend toward increased splenic expression in vivo.

### cGAMP supplementation in LPXs enhances the activation of splenic APCs

Having established that lipid composition influences LPX-mediated mRNA expression, we next investigated whether incorporation of the STING agonist cGAMP could enhance the immunostimulatory properties of DDAB-based LPXs. cGAMP was incorporated into liposomes during formulation and quantified using the procedure described in material and method prior to the evaluation of their ability to activate splenic APCs in vivo **(Figure 3A).** cGAMP encapsulation efficiency was above 95%, and the size and surface charge of cGAMP containing liposomes and LPXs were similar to non-cGAMP-containing liposomes and LPXs (**Figure S4A and B**). cGAMP supplementation markedly increased the activation of conventional type 1 and 2 dendritic cells (cDC1s, and cDC2s), as demonstrated by significantly elevated CD40, CD86 and MHC-II expression compared with unadjuvanted DDAB LPXs and the DOTMA control (**Figure 3B and C**). cGAMP containing LPXs increased both the proportion of cDC1 and cDC2 positive cells as well as the surface expression of CD40, CD86 and MH-II, indicating enhanced expression of these costimulatory markers. Macrophages also responded to cGAMP supplementation, and exhibiting increased expression of CD80 and CD86 compared with the unadjuvanted formulations **(Figure 3D**). Although the magnitude of these changes differed from those observed in dendritic cells, the results demonstrate that cGAMP supplementation influences multiple splenic APC populations. Altogether, these findings demonstrate that cGAMP supplementation substantially enhances the immunostimulatory activity of DDAB LPXs, promoting increased expression of costimulatory and antigen-presentation-associated markers across splenic APC populations. These results provided the rationale for subsequently investigating cGAMP supplementation in the optimized 18:1 PS-containing LPX formulation.

**Figure 3.**
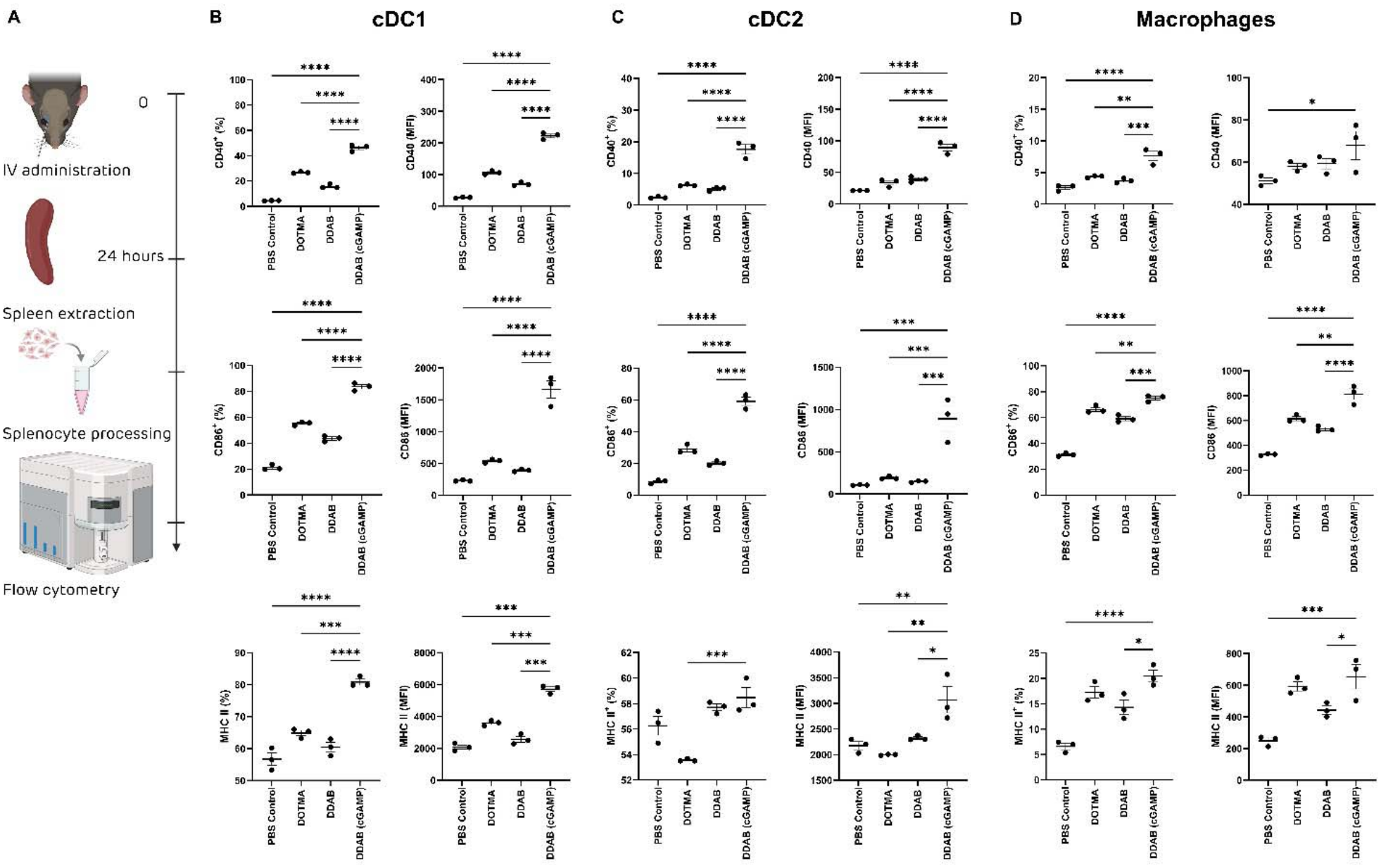
cGAMP supplementation enhances the activation of splenic APCs following LPX administration. (A) Experimental workflow. Mice received intravenous injections of DDAB (40:60) lipoplexes (LPXs), with or without cGAMP, the DOTMA reference formulation, or phosphate-buffered saline (PBS; naïve control). All LPX formulations contained the same mRNA sequence from a single production batch and were administered at an mRNA dose of 1 mg/kg. cGAMP was incorporated during liposome preparation at a dose of 0.21 mg/kg and quantified using the procedure described in the Materials and Methods. Spleens were collected 24 h after administration, processed into single-cell suspensions, and analyzed by flow cytometry. (B, C, D) Expression of the activation-associated markers CD40, CD86 and major histocompatibility complex II (MHC-II) in splenic conventional type 1 dendritic cells (cDC1s; B), conventional type 2 dendritic cells (cDC2s; C), and macrophages (D). Data are presented as the percentage of marker-positive cells, and median fluorescence intensity (MFI), as indicated. Individual points represent individual mice, and horizontal bars indicate mean ± SD. Statistical comparisons were performed by one-way ANOVA with Dunnett’s multiple-comparisons test against the cGAMP-containing LPX formulation. Statistical significance is indicated as *P < 0.05, **P < 0.01, ***P < 0.001 and ****P < 0.0001.

### Nucleoside modification and adjuvants influence the immunogenicity of DDAB-based LPXs

Having optimized LPX composition and demonstrated enhanced APC activation following cGAMP supplementation, we next investigated the effects of mRNA nucleoside modification and immunomodulatory adjuvants on Ag-specific CD8^+^ T-cell responses **(Figure 4).** Mice received three intravenous immunizations on days 0, 3 and 8 with the optimized DDAB/18:1 PS formulation containing ovalbumin (OVA)-encoding mRNA **(Figure 4A).** We compared unmodified and N1-methylpseudouridine modified mRNA (m1Ψ), with additional groups receiving IL-12-encoding mRNA, cGAMP or their combination. Splenic Ag-specific CD8^+^ T-cell responses were evaluated on days 13 and 20 using SIINFEKL tetramer staining. Unmodified OVA mRNA elicited a greater frequency of Ag-specific CD8^+^ T cells compared to m1Ψ-modified OVA mRNA at day 13, with approximately 20% and 10% of splenic CD8^+^ T cells positive for SIINFEKL tetramers, respectively (**Figure 4B).** Supplementation with IL-12 mRNA, cGAMP or their combination did not significantly increase the frequency of tetramer-positive CD8^+^ T-cell relative to the unmodified mRNA formulation. Ag-specific CD8⁺ T-cell responses declined across treatment groups by day 20, consistent with contraction of the vaccine-induced response. Despite contraction, IL-12, cGAMP, and IL-12 + cGAMP groups showed a lower overall decrease suggesting improved persistence of the antigen-specific pool compared to groups without immunomodulatory adjuvants or unmodified nucleosides.

**Figure 4.**
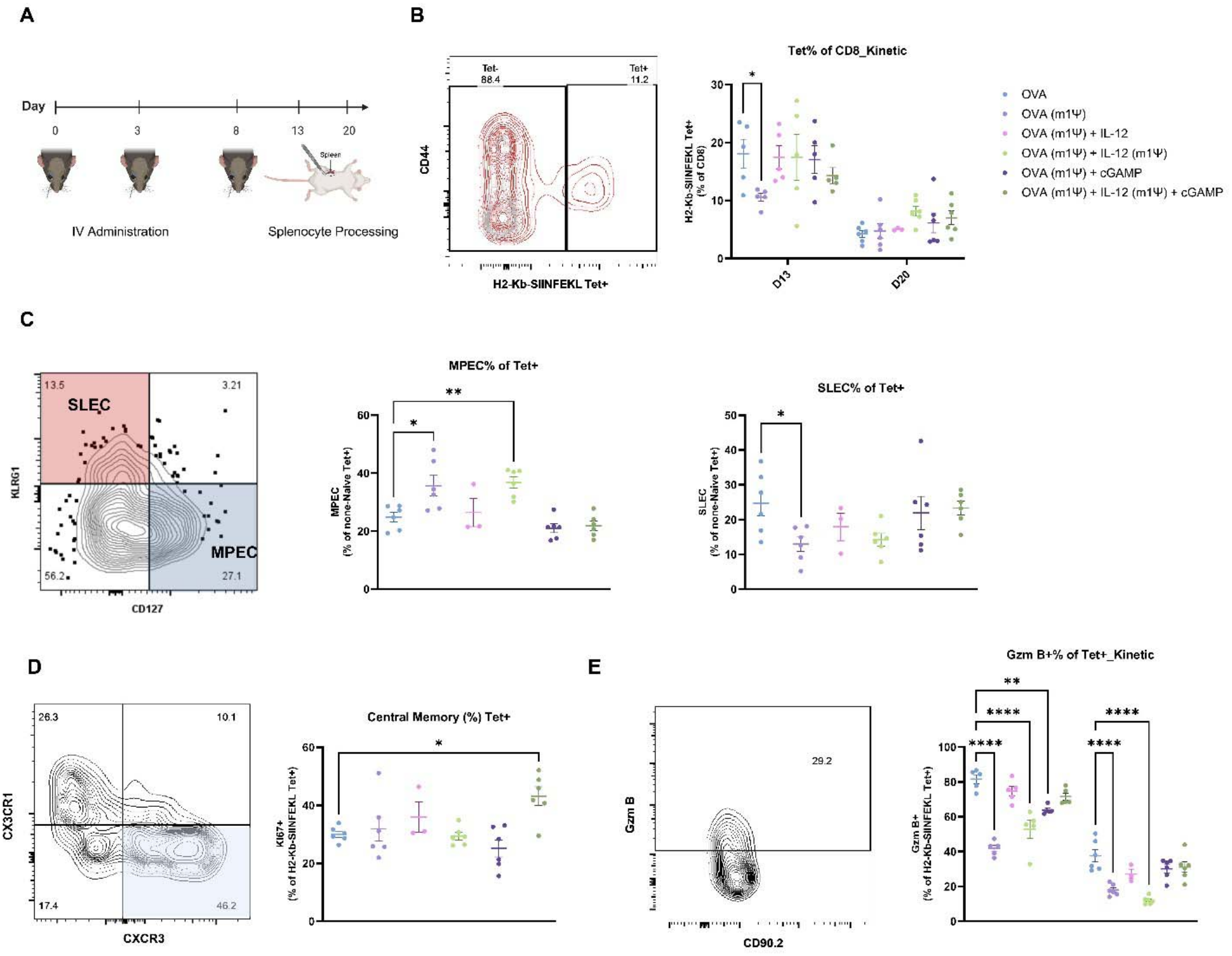
nucleoside modification and adjuvants modulate antigen specific CD8 T-cell responses following vaccination with optimized DDAB-based LPXs. (A) Experimental immunization schedule. Mice received three intravenous immunizations as per Krantz et al on days 0, 3 and 8. Spleens were collected on days 13 and 20 for analysis of antigen-specific CD8⁺ T-cell responses. (B) representative flow cytometry plot of H-2Kᵇ–SIINFEKL tetramer staining (left) and frequencies of tetramer-positive CD8⁺ T cells at days 13 and 20 (Right). Vaccination groups included unmodified or N1-methylpseudouridine (m1Ψ)-modified OVA mRNA formulated in DDAB/18:1 PS LPXs, with or without IL-12-encoding mRNA and/or cGAMP, and the DOTMA reference formulation. (C) Representative flow cytometry plots and quantification of KLRG1⁻CD127⁺ memory precursor effector cells (MPECs) and KLRG1⁺CD127⁻ short-lived effector cells (SLECs) among H-2Kᵇ–SIINFEKL tetramer-positive CD8⁺ T cells. (D) Representative flow cytometry plot and quantification of the indicated CXCR3/CX3CR1-defined population among tetramer-positive CD8⁺ T cells. (E) Representative flow cytometry plot and quantification of granzyme B-positive antigen-specific CD8⁺ T cells at days 13 and 20. Individual points represent individual mice, and data are presented as mean ± SD. Statistical comparisons were performed by one-way ANOVA with Dunnett’s multiple-comparisons test against the unmodified OVA mRNA formulation. Statistical significance is indicated as *P < 0.05, **P < 0.01, ***P < 0.001 and ****P < 0.0001.

To better understand the immune responses induced by these vaccines, we examined KLRG1 and CD127 expression (CD8⁺ T-cell differentiation) within the tetramer-positive population. Vaccination with m1Ψ-modified OVA mRNA increased the proportion of KLRG1⁻CD127⁺ memory precursor effector cells (MPECs) relative to unmodified mRNA **(Figure 4C)** whereas unmodified mRNA favored a higher proportion of KLRG1⁺CD127⁻ short-lived effector cells (SLECs). IL-12-containing formulations exhibited intermediate responses **(Figure 4C).** These findings suggest that mRNA nucleoside modification influences not only the magnitude of Ag-specific CD8^+^ T-cell responses but also their differentiation phenotype. We further assessed the expression of CXCR3 and CX3CR1^48,49^ (trafficking potential, and differentiation) within the tetramer-positive CD8^+^ T-cell population. Most formulations induced comparable CXCR3/CX3CR1 frequencies, whereas the combination of m1Ψ-modified OVA mRNA, IL-12 mRNA and cGAMP increased its frequency relative to the unmodified OVA mRNA formulation (**Figure 4D**).

Finally, we assessed the expression of granzyme B (GrB) as a marker associated with cytotoxic effector T-cell differentiation. Unmodified OVA mRNA induced a high frequency of GrB^+^ Ag-specific CD8⁺ T cells at the early time point, exceeding several m1Ψ modified mRNA formulations (**Figure 4E**). Notably, supplementation with both IL-12 mRNA and cGAMP was associated with a comparatively high frequency of GrB^+^ cells among the modified nucleoside mRNA groups. GrB^+^ frequencies declined over time across treatment groups. Additional analyses of Ki-67^50,51^(proliferation), CD11a^52^ (activation) and CD44 (activation) revealed generally comparable expression patterns among the vaccination groups **(Figure S5A, B, C, D and E**).

Together, these findings indicate that mRNA nucleoside modification and immunomodulatory adjuvants differentially influence Ag-specific CD8⁺ T-cell expansion, differentiation and cytotoxic effector phenotype. Unmodified OVA mRNA favored a stronger early Ag-specific response, whereas selected adjuvant-containing formulations altered CD8⁺ T-cell differentiation and GrB expression without consistently increasing the overall frequency of Ag-specific cells.

### Nucleoside modification and adjuvants in DDAB-based LPXs influence Ag-specific CD8⁺ T-cell functionality and systemic cytokine responses

We next investigated whether mRNA nucleoside modification and immunomodulatory supplementation influenced their functional cytokine responses. Vaccination with optimized DDAB/18:1 PS LPXs containing m1Ψ-modified OVA mRNA and m1Ψ-modified IL-12 mRNA significantly increased the frequencies of IL-2^+^ and TNF-α^+^ CD8^+^ T cells compared with unmodified OVA mRNA LPXs. In contrast, m1Ψ-modified OVA mRNA alone induced a significantly higher frequency of IFN-γ⁺ CD8⁺ T cells than unmodified OVA mRNA. Although several formulations supplemented with IL-12 mRNA or cGAMP exhibited numerically higher frequencies of cytokine-producing CD8⁺ T cells, these differences were not statistically significant **(Figure 5A**).

**Figure 5.**
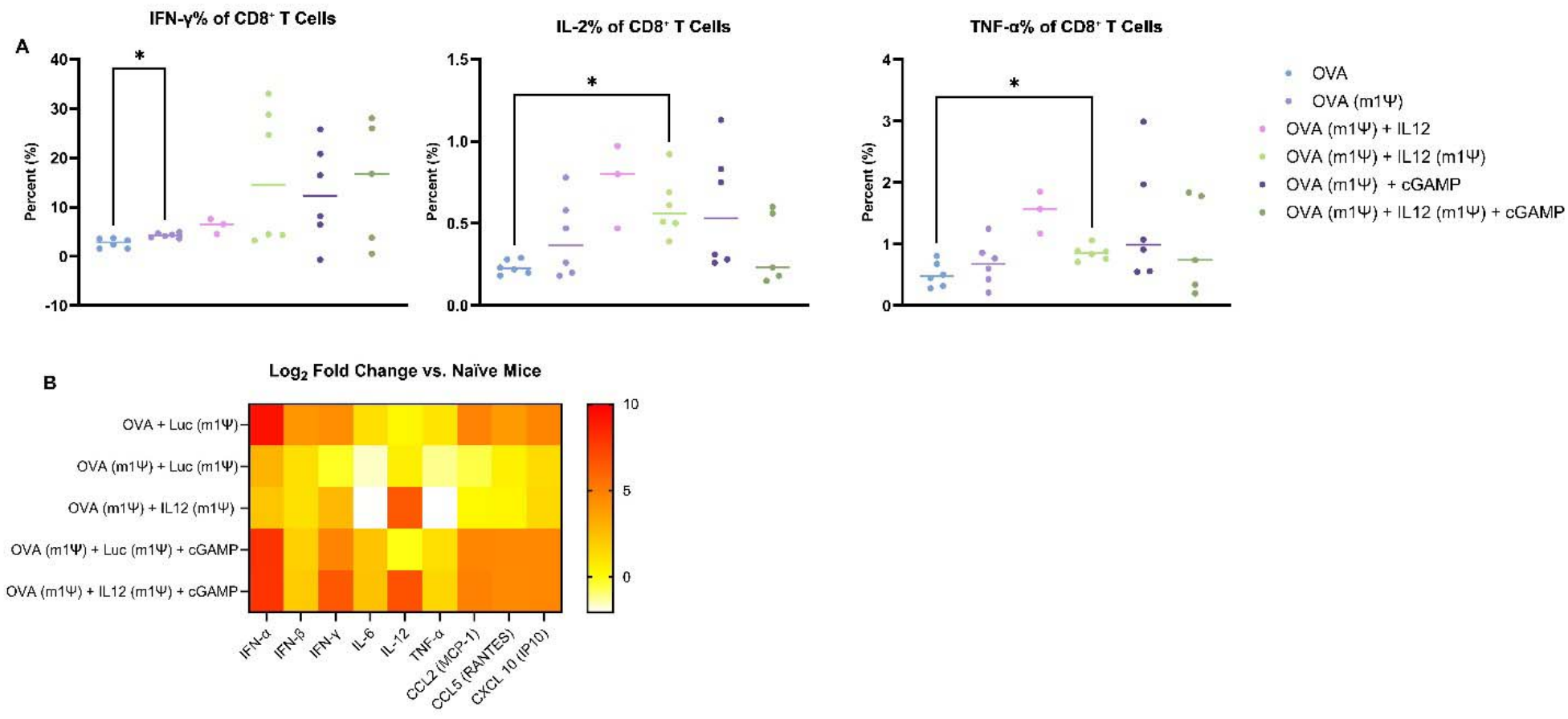
nucleoside modification and immunomodulatory adjuvants influence antigen-specific CD8⁺ T-cell cytokine production and systemic inflammatory responses. (A) Frequencies of IFN-γ⁺, IL-2⁺, and TNF-α⁺ CD8⁺ T cells following ex vivo restimulation with SIINFEKL. groups included unmodified or (m1Ψ)-modified OVA mRNA formulated in optimized DDAB/18:1 PS lipoplexes, with or without IL-12-encoding mRNA and/or cGAMP. (B) Systemic cytokine and chemokine responses following intravenous vaccination. Serum was collected after the first immunization of mice pre-inoculated with B16F0-OVA (4 days prior to LPX administration) and analyzed using a LEGENDplex multiplex immunoassay. The heatmap depicts log₂ fold changes relative to naïve mice for IFN-α, IFN-β, IFN-γ, IL-6, IL-12, TNF-α, CCL2 (MCP-1), CCL5 (RANTES), and CXCL10 (IP-10). Each point represents an individual mouse, and horizontal bars indicate group means. Statistical comparisons in (A) were performed by one-way ANOVA with Dunnett’s multiple-comparisons test against the unmodified OVA mRNA formulation; no statistical comparisons were performed on the heatmap in (B). Statistical significance is indicated as *P < 0.05.

To support our findings, we measured systemic cytokine and chemokine responses 6 hours post vaccination. LPX formulations induced distinct systemic cytokine and chemokine profiles, including changes in IFN-α, IFN-β, IFN-γ, IL-6, IL-12, TNF-α, CCL2, CCL5, and CXCL10. Unmodified mRNA-containing LPXs elicited relatively high responses across several inflammatory mediators, whereas formulations containing m1Ψ-modified mRNA exhibited variable responses depending on IL-12 mRNA and cGAMP supplementation (**Figure 5B**). The formulation combining m1Ψ-modified OVA mRNA, m1Ψ-modified IL-12 mRNA, and cGAMP exhibited broadly elevated cytokine and chemokine responses relative to naïve controls. The comparison of DDAB/18:1 PS LPXs and the reference control, both prepared with modified mRNA, showed similar cytokine profile, with DOTMA LPXs inducing higher IFN-α, and CXCL10 (**Figure S6**) suggesting an equal or slightly better safety profile for the base DDAB/18:1 PS liposome formulation.

Together, these findings demonstrate that mRNA nucleoside modification and immunomodulatory supplementation differentially influence Ag-specific CD8⁺ T-cell cytokine production and systemic inflammatory responses. For instance, LPXs that elicited greater early frequencies of Ag-specific CD8⁺ T cells (**Figure 4**) did not consistently induce the highest frequencies of cytokine-producing CD8⁺ T cells (**Figure 5**), highlighting differences between the magnitude and functional characteristics of vaccine-induced immune responses.

### IL-12 mRNA and cGAMP supplementation enhances the antitumor efficacy of DDAB-based LPXs

We next evaluated the therapeutic efficacy of these LPX formulations in a B16F0-OVA melanoma model (**Figure 6A**) using a similar dosing and regiment as Kranz et al^12^. Individual tumor growth trajectories revealed substantial differences in tumor progression among treatment groups (**Figure 6B**). Mice receiving empty DDAB-based liposomes or DOTMA LPXs containing m1Ψ-modified OVA mRNA exhibited rapid tumor progression and reached study endpoints earlier than the other treatment groups. In contrast, DDAB/18:1 PS LPXs containing m1Ψ-modified OVA mRNA delayed tumor growth relative to these control groups confirming that improved LPX potency (**Figure 2**) could be beneficial for antitumor vaccines. Further improvements in tumor control were observed with unmodified OVA mRNA or supplementation of modified OVA mRNA with IL-12 mRNA or cGAMP. Our data show that LPX formulation combining nucleoside modified mRNA encoding OVA antigen, Il-12 (adjuvant), and the small molecule cGAMP (adjuvant) exhibited the most sustained tumor growth control with two animals (33%) showing no measurable tumor growth at day 42 (**Figure 6B**). Gross examination of excised tumors and group-level tumor growth trajectories were consistent with the differences observed in longitudinal tumor measurements (**Figure 6C and D**). Differences in tumor growth were accompanied by corresponding survival outcomes (**Figure 6E**). Together, these findings demonstrate that the optimized DDAB/18:1 PS LPX platform supports therapeutic antitumor activity in the B16F0-OVA model. Notably, combining IL-12 mRNA and cGAMP with nucleoside modified OVA mRNA was associated with the most durable tumor control and survival outcomes, supporting the potential of complementary immunomodulatory strategies to improve mRNA-based cancer vaccination.

**Figure 6.**
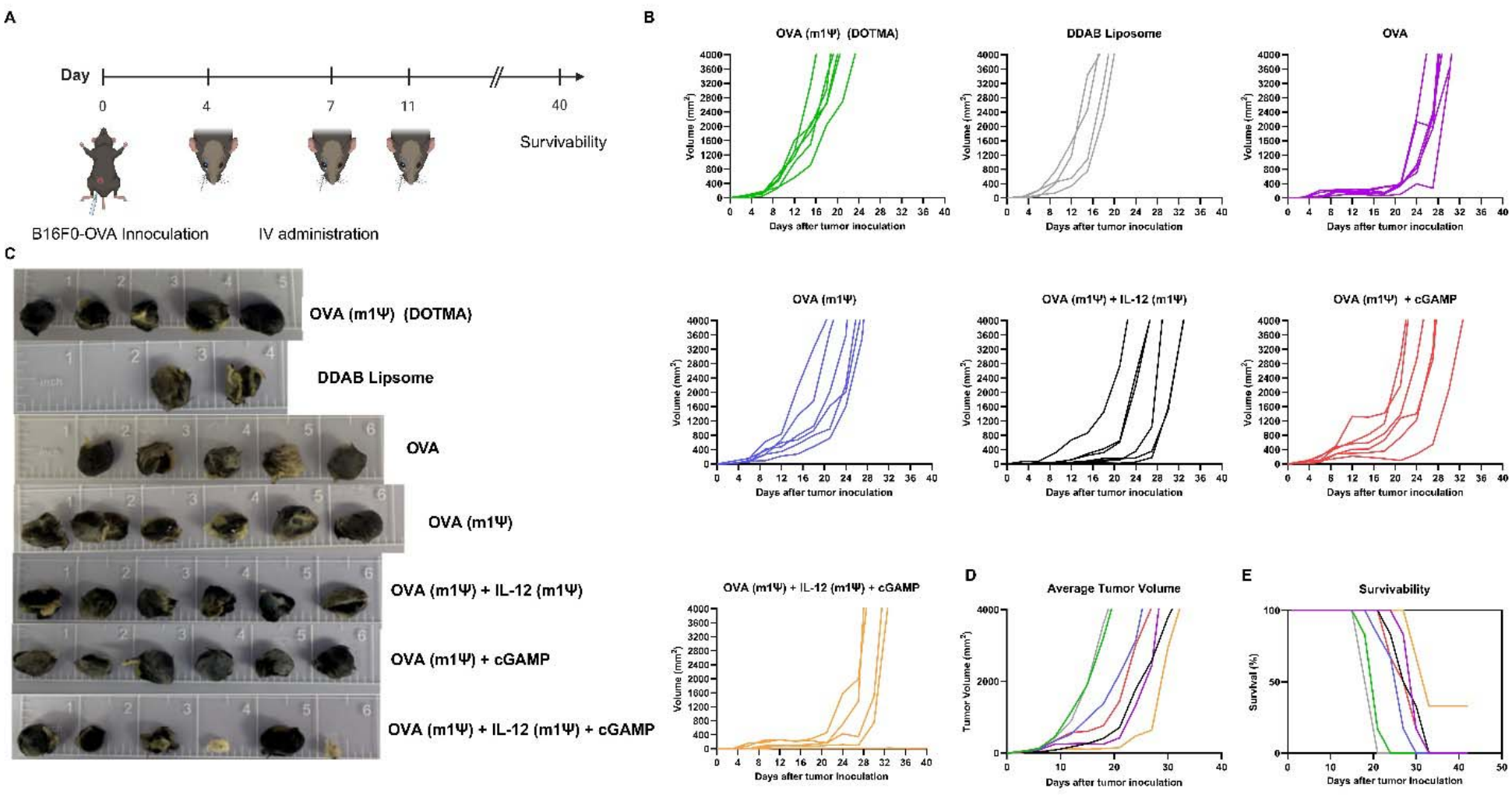
IL-12 mRNA and cGAMP supplementation improves tumor control and survival following therapeutic vaccination with optimized DDAB based LPXs. (A) Experimental design of the therapeutic B16F0-OVA melanoma model. Mice were inoculated subcutaneously with B16F0-OVA cells on day 0 and received intravenous vaccinations on days 4, 7, and 11as per Kranz et al12. Tumor growth and survival were monitored throughout the study. (B) Individual tumor growth trajectories following treatment with empty DDAB-based liposomes, DOTMA LPXs containing N1-methylpseudouridine (m1Ψ)-modified OVA mRNA, or optimized DDAB/18:1 PS LPXs containing unmodified or m1Ψ-modified OVA mRNA, with or without m1Ψ-modified IL-12 mRNA and/or cGAMP. Each line represents an individual mouse. (C) Representative gross images of excised tumors from the indicated treatment groups at their respective collection endpoints. (D) Mean tumor volume over time for each treatment group. (E) Kaplan–Meier curves showing the proportion of mice remaining below the predefined tumor-volume endpoint of 4,000 mm³. Animals not reaching the endpoint by day 42 were sacrificed at termination of study (day 42). Two of six mice receiving the combination of m1Ψ-modified OVA mRNA, m1Ψ-modified IL-12 mRNA, and cGAMP had no palpable or measurable tumors at the final assessment.

## 4. Discussion

The performance of systemically administered mRNA lipoplexes (LPXs) as cancer vaccines depends on their capacity to target specific antigen presented cells (APCs) in the spleen, and their ability to create an inflammatory environment that induce short- and long-term effector and memory antigen specific T cell responses without causing excess inflammation or systemic toxicity. LPX formulations based on the 1,2-di-O-octadecenyl-3-trimethylammonium propane (DOTMA) cationic lipid have shown promising results in the clinic^28^.

In this study, we build upon the reference work that established the clinical formulation and addressed several questions pertaining to the influence of lipid composition, molar ratio, nucleoside modification and the supplementation with immunomodulatory adjuvants for improved vaccine performance. We show that didodecyldimethylammonium bromide (DDAB) formulated at a specific molar ratio with the helper lipid 1,2-dioleoyl-sn-glycero-3-phosphoethanolamine (DOPE) outperformed the DOTMA based reference formulation both *in vitro* and *in vivo* (**Figure 1**). Our data also indicated that optimization of the molar ratio of cationic lipid is critical for its performance with DDAB achieving its highest potency at 40% mol ratio (**Figure 1B**) whereas DOTMA performed best at 20% (**Figure S8**).

Helper lipids play important roles in membrane organization, lipid packing, surface charge and interaction with lipid membranes^12, 53–55^. Recent studies have shown that modifying the helper lipid composition in lipid nanoparticles can influence mRNA expression, storage stability and organ specific delivery^56, 57, 58^. In addition, Vadovics et al^59^, showed that 18:1 PS containing LNPs improved T cell responses of nucleoside modified mRNA. Therefore, we hypothesized that introducing helper lipids with distinct headgroups, charges, and membrane-packing properties into DDAB liposomes could improve formulation stability while preserving or enhancing functional mRNA delivery. Incorporation of 18:1 phosphatidylserine (PS) further improved mRNA expression both *in vitro and in vivo* (**Figure 2A and B**). Most importantly, we found that the incorporation of 18:1 PS improved functional activity of mRNA during storage at 4 °C (**Figure 2C**) that could potentially result from improved stabilization of liposome membranes during refrigeration (liposome integrity and improved lamellar structures)^60,61^. These results extend the principle established by Kranz et al.^12^ that lipid composition and LPX physicochemical properties strongly influence the performance of intravenously administered RNA vaccines.

Beyond delivery optimization, the incorporation of the Stimulator of Interferon Gene (STING) agonist cGAMP into DDAB LPXs increased expression of activation and costimulatory markers, particularly CD40, CD86 and MHC-II, on the surface of conventional dendritic cells (cDC1 and cDC2) and macrophages (**Figure 3**). These findings support cGAMP supplementation as a means of increasing APC activation-associated phenotypes, consistent with the immunostimulatory potential of cyclic dinucleotide STING agonists^62^. Despite strong APC activation, molecular activation of the STING pathway or direct proof of enhanced antigen presentation was not investigated in this work but could strengthen the interpretation of our findings and conclusions.

The adaptive immune studies revealed that mRNA nucleoside chemistry and immunomodulatory supplementation influenced different features of vaccine-induced CD8⁺ T cells. Unmodified OVA mRNA generated higher early frequencies of SIINFEKL tetramer-positive (Tet^+^) cells and a strong granzyme B (GrB) positive response, whereas m1Ψ modified mRNA was associated with a greater proportion of memory precursor effector cells (MPEC) (**Figure 4**). The observed difference agrees with prior observations that unmodified mRNA formulated into lipid nanoparticles (LNPs) promote type I interferon-dependent antitumor responses in a melanoma model^30^. Additional immunophenotyping of antigen (SIINFEKL+) specific CD8^+^ T cells using the KLRG1, CD127, CXCR3, and CX3CR1 surface markers identified differences in effector- and memory-associated phenotypes (**Figure 4**). These markers inform differentiation and potential trafficking programs, but cannot establish durable memory, intratumoral migration, or recall capacity without direct functional studies^46, 63^.

Functional analyses also highlighted that the frequency of Tet^+^ cell alone does not capture the full vaccine response. Following SIINFEKL restimulation, modified OVA mRNA increased the frequency of IFN-γ-positive CD8⁺ T cells, while supplementation with modified IL-12 mRNA increased the frequencies of IL-2^+^ and TNF-α^+^ CD8^+^ T-cells.

In our study, the profile of serum cytokine and chemokine varied across formulations six hours after the first LPX injection indicating distinct early systemic responses. The beneficial effects of IL-12 mRNA adjuvantation on CD8⁺ T-cell differentiation and effector function have also been documented for mRNA-LNP vaccines^46^. Nevertheless, the present data does not establish synergy between IL-12 and cGAMP, which would require additional experiments, and appropriate controls.

In the therapeutic B16F0-OVA model, the formulation combining m1Ψ-modified OVA mRNA, m1Ψ-modified IL-12 mRNA, and cGAMP showed the most durable tumor control. Notably, two of six mice had no palpable or measurable tumors on day 42, despite heterogeneous responses within the group. This outcome suggests that combining antigen delivery with complementary immune modulators may improve efficacy beyond maximizing early circulating or splenic tetramer frequencies alone.

Despite encouraging results, we cannot generalize our findings to endogenous tumor antigens and more heterogeneous cancers due to the use of the highly immunogenic model antigen and a single syngeneic melanoma model in our studies, and to the fact that Tumor-infiltrating antigen-specific T cells (TILs), memory recall, and the cellular distribution of cGAMP were not evaluated herein. Future studies should address these mechanisms, assess tolerability beyond body weight (**Figure S15**) and a single early cytokine time point (**Figure 5**), and examine neoantigen-encoding LPXs in additional tumor models.

## 5. Conclusion

Collectively, these findings establish that optimization of LPX lipid composition, mRNA nucleoside chemistry, and immunomodulatory supplementation influences the immunogenicity and therapeutic performance of systemically administered mRNA cancer vaccines. DDAB-based LPXs incorporating 18:1 PS supported antigen-specific CD8⁺ T-cell responses, while IL-12 mRNA and cGAMP supplementation modulated T-cell functionality and systemic cytokine induction. In the therapeutic B16F0-OVA model, the combination of m1Ψ modified OVA mRNA, m1Ψ-modified IL-12 mRNA, and cGAMP provided the most durable tumor control and survival outcomes, highlighting the potential of coordinated formulation and immunomodulatory optimization for mRNA cancer vaccine development.

## 8 Author Contributions

Conceptualization: M.-G.A. Formal Analysis: D.O., Y.-K.P., and M.-G.A. Investigation: D.O., Y.-K.P., G.D., T.A., and T.P. Formulation and physicochemical characterization: D.O. Lipid quantitation by HPLC-CAD: D.O. and T.A. In vivo biodistribution and potency: D.O., Y.-K.P., and T.P. Tetramer staining: Y.-K.P. Polyfunctional T-cell analysis: G.D. Melanoma therapeutic tumor model: D.O. and Y.-K.P. Visualization: D.O. and Y.-K.P. Project administration: M.-G.A. Supervision: M.-G.A. Writing: M.-G.A. and D.O. Funding Acquisition: M.-G.A.

## 10 Acknowledgments

The authors would like to thank Dr Anthony Phan for their insightful discussion regarding antigen specific CD8 T cell responses and for providing reagents for experimental studies. The authors would also like to thank Nobel Laureat Prof Drew Weissman from the Penn Institute for RNA innovation for providing support.

## 12 Supplementary Material

The Supplementary Material for this article (Figures S1–S15 and Tables S1–S7) is provided as a separate file.

## 13 Data Availability Statement

The data supporting the conclusions of this article will be made available by the authors upon reasonable request.

