## Supplemental files for "Engineering mRNA Lipoplexes to Enhance Cancer Vaccine Immunogenicity and Efficacy"

*** Correspondence:** Mohamad-Gabriel Alameh ([mg.alameh@pennmedicine.upenn.edu](mailto:mg.alameh@pennmedicine.upenn.edu) or [alamehm@chop.edu](mailto:alamehm@chop.edu))

**SUPPLEMENTARY DATA AND INFORMATION**

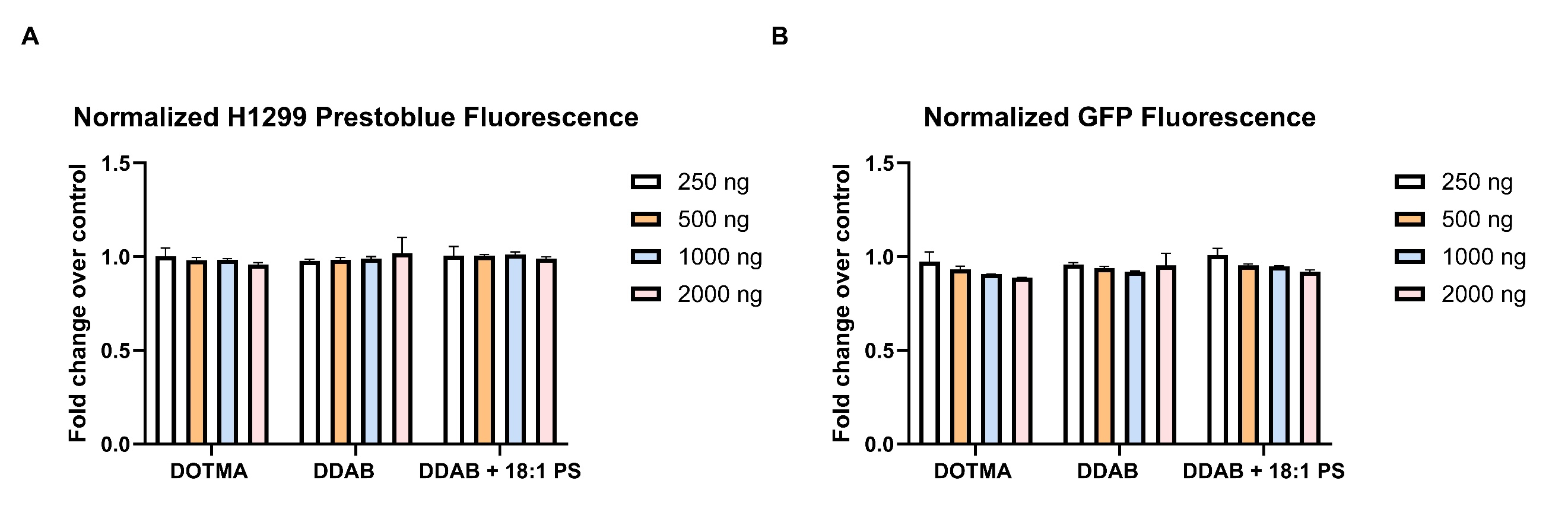

**Figure S1. Cell viability comparing DOTMA at a 20:80 mol% ratio to DDAB and DDAB + PS at 40% mol ratios, 24 hours post cell transfection.** (A) Normalized PrestoBlue fluorescence of H1299 cells after 10 minutes of incubation at 37 °C. (B) Normalized GFP fluorescence of GFP-expressing H1299 cells after 10 minutes of incubation at 37 °C.

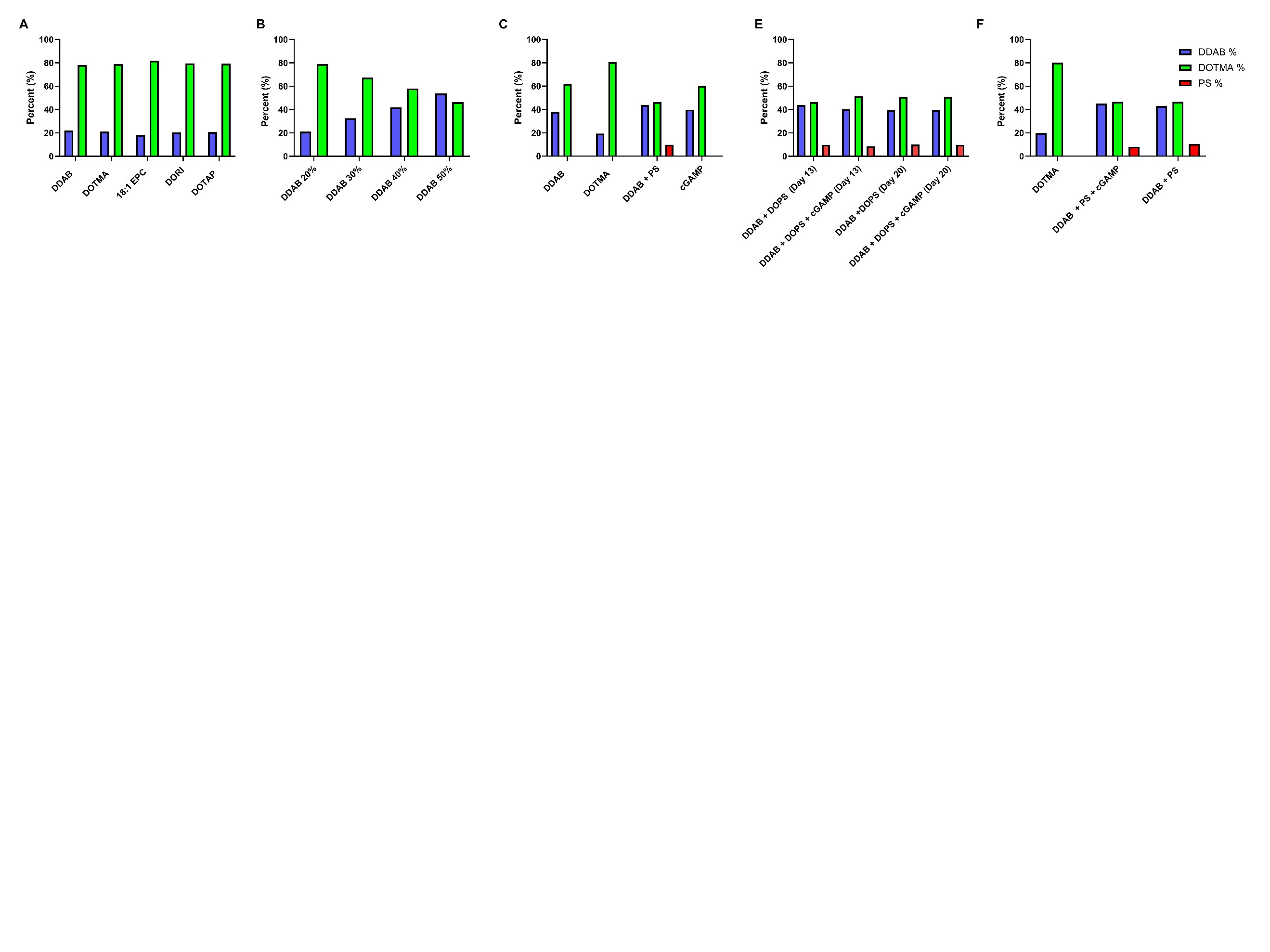

**Figure S2. HPLC composition of liposome formulations used throughout the studies shows consistent target mol ratios.** (A) HPLC composition of liposomes from the initial study formulated at a 20:80 mol ratio of cationic:DOPE. (B) HPLC composition of DDAB at varying mol ratios ranging from 20–50% DDAB. (C) HPLC ratios of dose-response analysis and comparison with phosphatidylserine (PS) inclusion in DDAB formulations. (D) HPLC composition of liposomes used in polyfunctional studies. (E) HPLC composition of liposomes used in the tumor model.

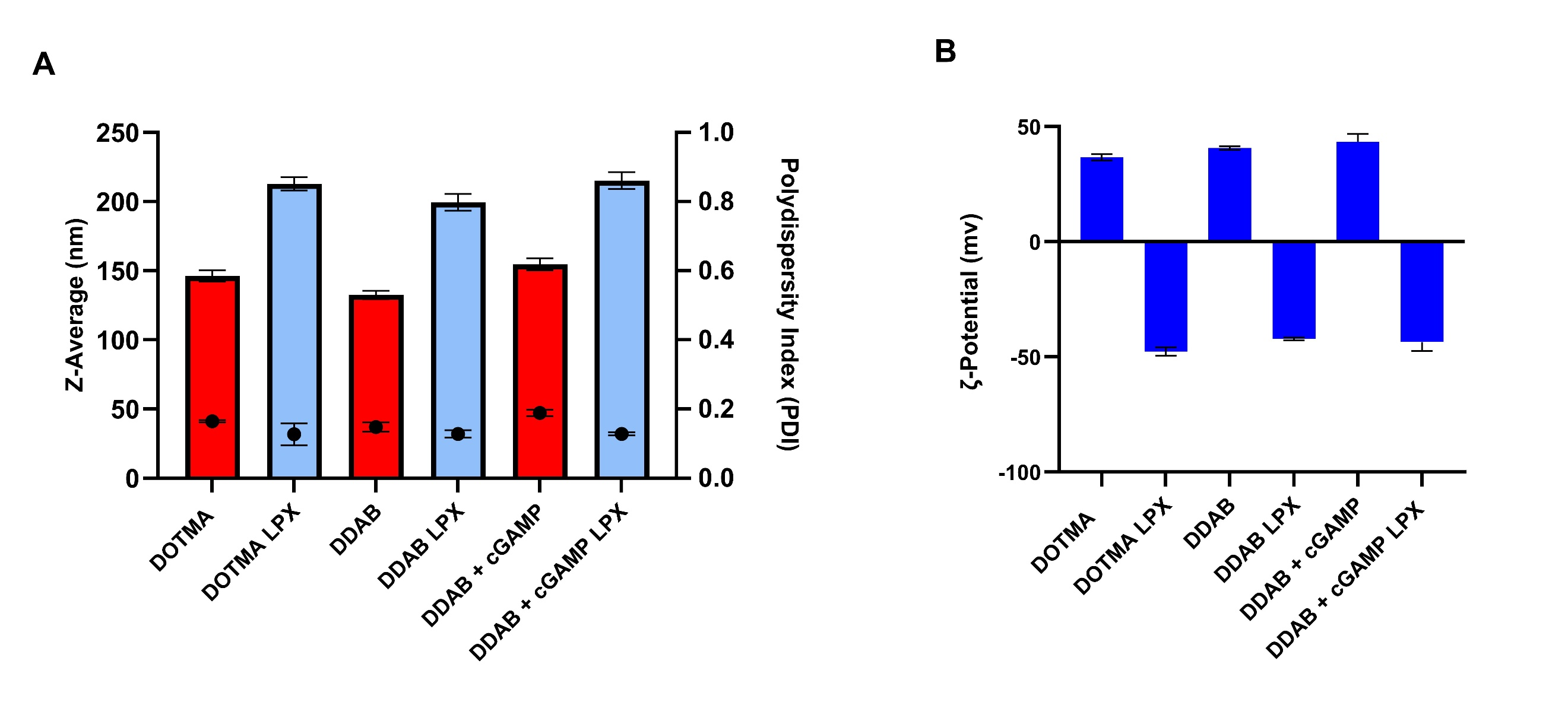

**Figure S3.** (A) Size of liposomes and LPXs during the APC activation study. (B) Zeta potential of liposomes and LPXs during the APC activation study.

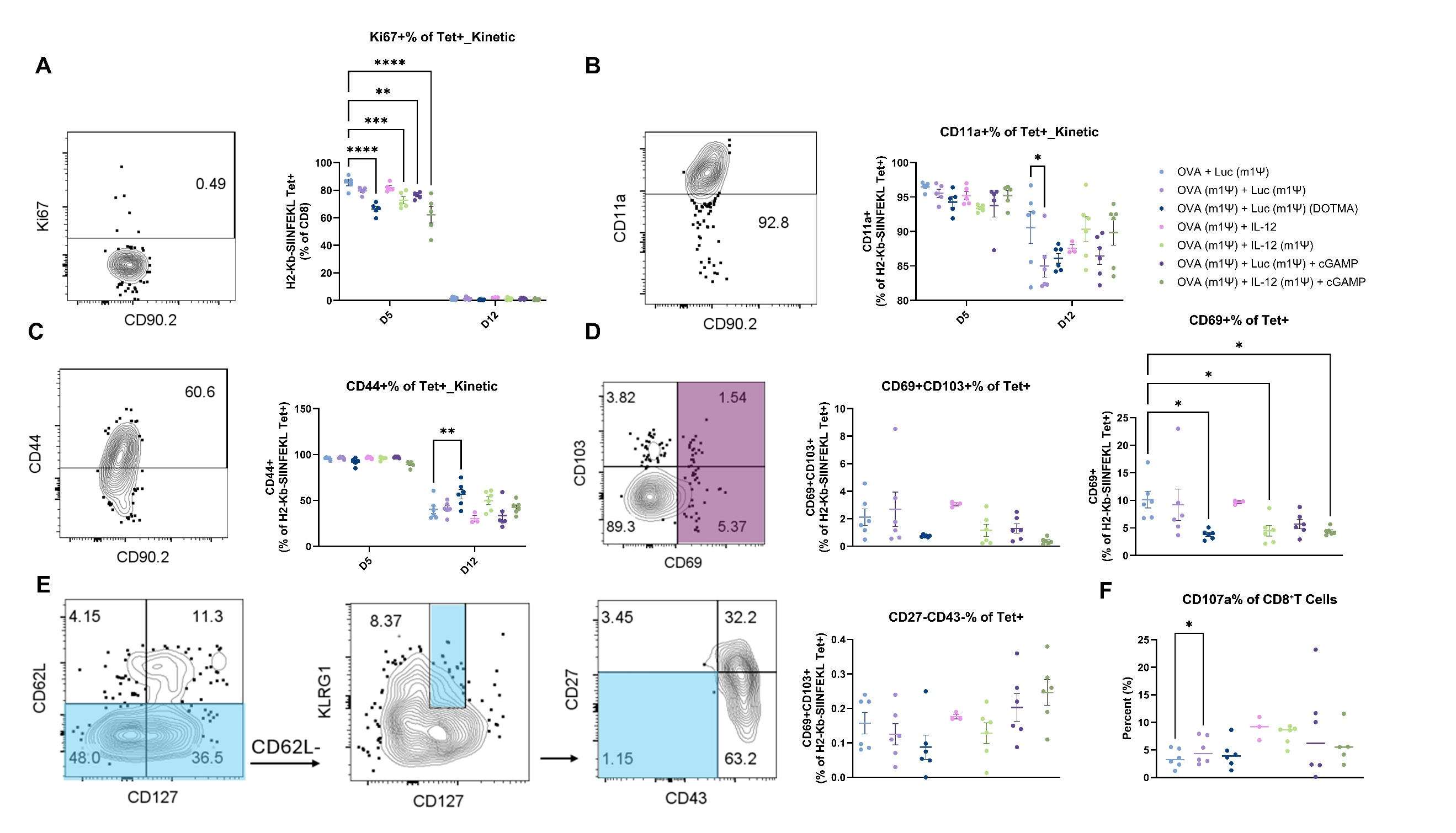

**Figure S4. Percent of activation markers on tetramer CD8+ T cells.** (A–F) Percent tetramer-positive CD8 T cells at 5 and 13 days post third immunization for (A) Ki67+, (B) CD11a+, (C) CD44+, (D) CD69+ and CD69+CD103+, and (E) CD62L–KLRG1+CD127IntCD43–CD27–. (F) Percent CD107a+ CD8 T cells after stimulation with SIINFEKL 20 days post last immunization during the polyfunctional study.

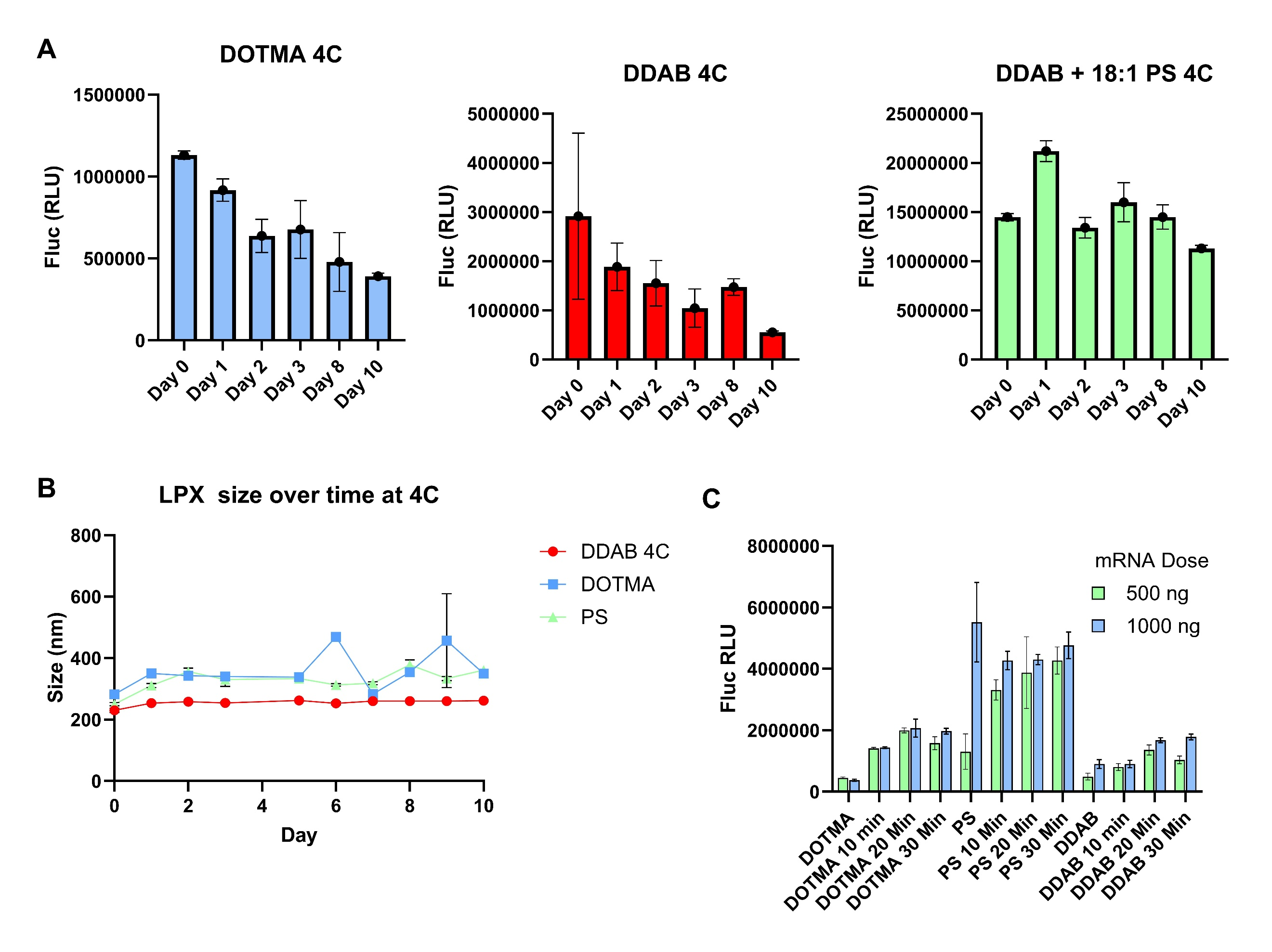

**Figure S5. DDAB + PS maintains higher Luc expression over 10 days at 4 °C compared to DOTMA and DDAB with no PS.** (A) Fluc expression of chosen LPXs stored at 4 °C over 10 days at 1000 ng doses in H1299 cells. (B) Size of chosen LPXs over 10 days at 4 °C. (C) Fluc expression of chosen LPXs stored in 50% FBS over 30 minutes.

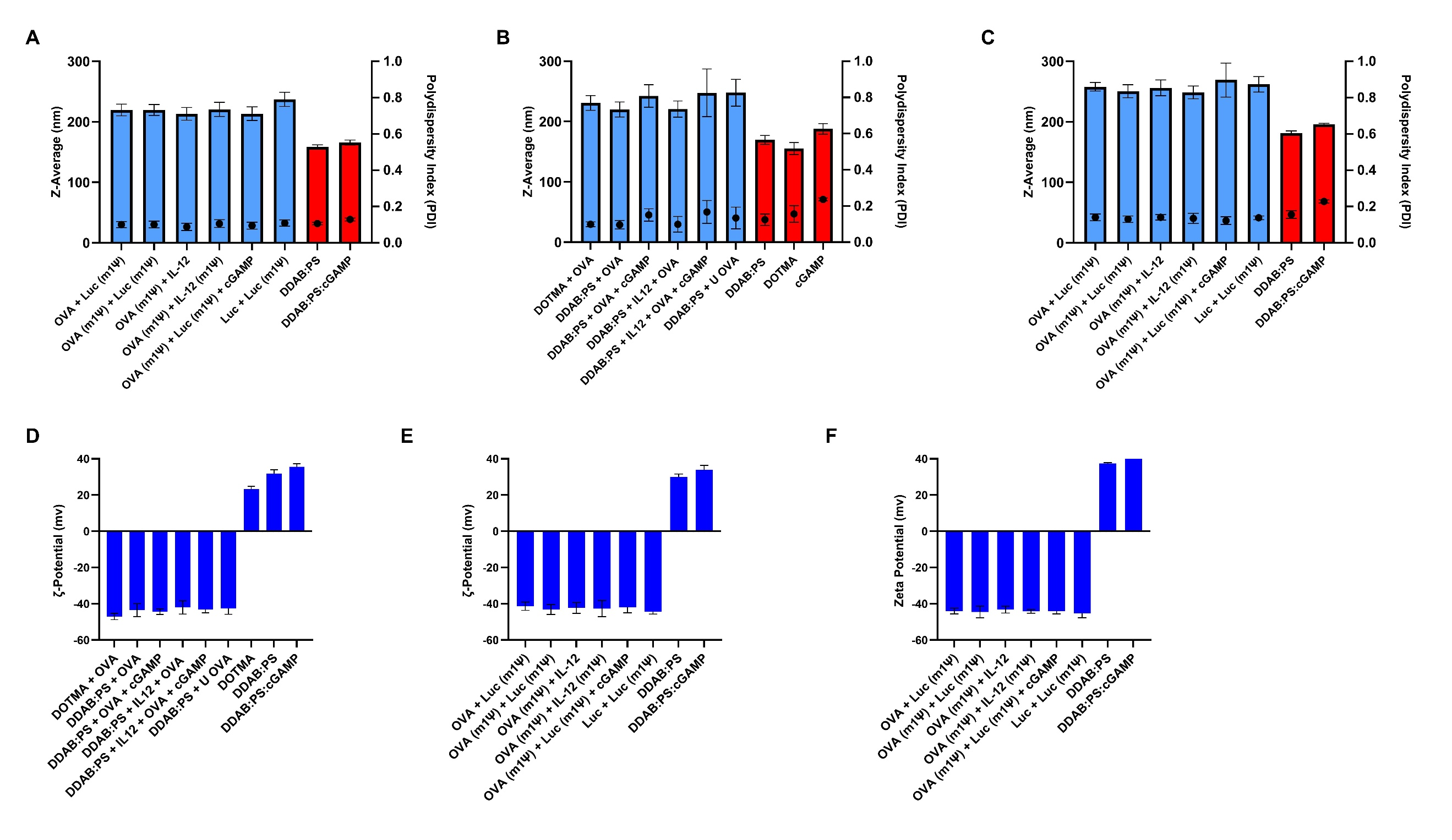

**Figure S6. Characterization of liposomes and LPXs from polyfunctional and tumor studies.** (A–C) Size and PDI of liposomes (red) and LPXs (blue) from (A) the tumor study, (B) the polyfunctional study after 13 days, and (C) the polyfunctional study after 20 days. (D–F) Zeta potential of liposomes and LPXs from (D) the tumor study, (E) the polyfunctional study after 13 days, and (F) the polyfunctional study after 20 days.

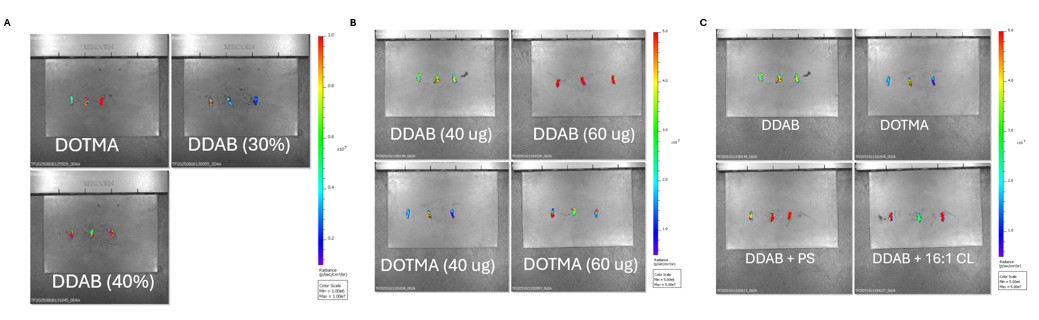

**Figure S7. IVIS images of mouse spleen used in studies.** (A) Comparison of DOTMA and DDAB at 30% and 40% cationic molar ratios in mouse spleen, assessed by luminescence imaging via IVIS. (B) Comparison of IVIS luminescence in a dose-response study using 40% DDAB versus 20% DOTMA as the standard. (C) Comparison of standard DDAB and DOTMA versus DDAB with PS and DDAB with 16:1 CL, assessed by luminescence via IVIS imaging.

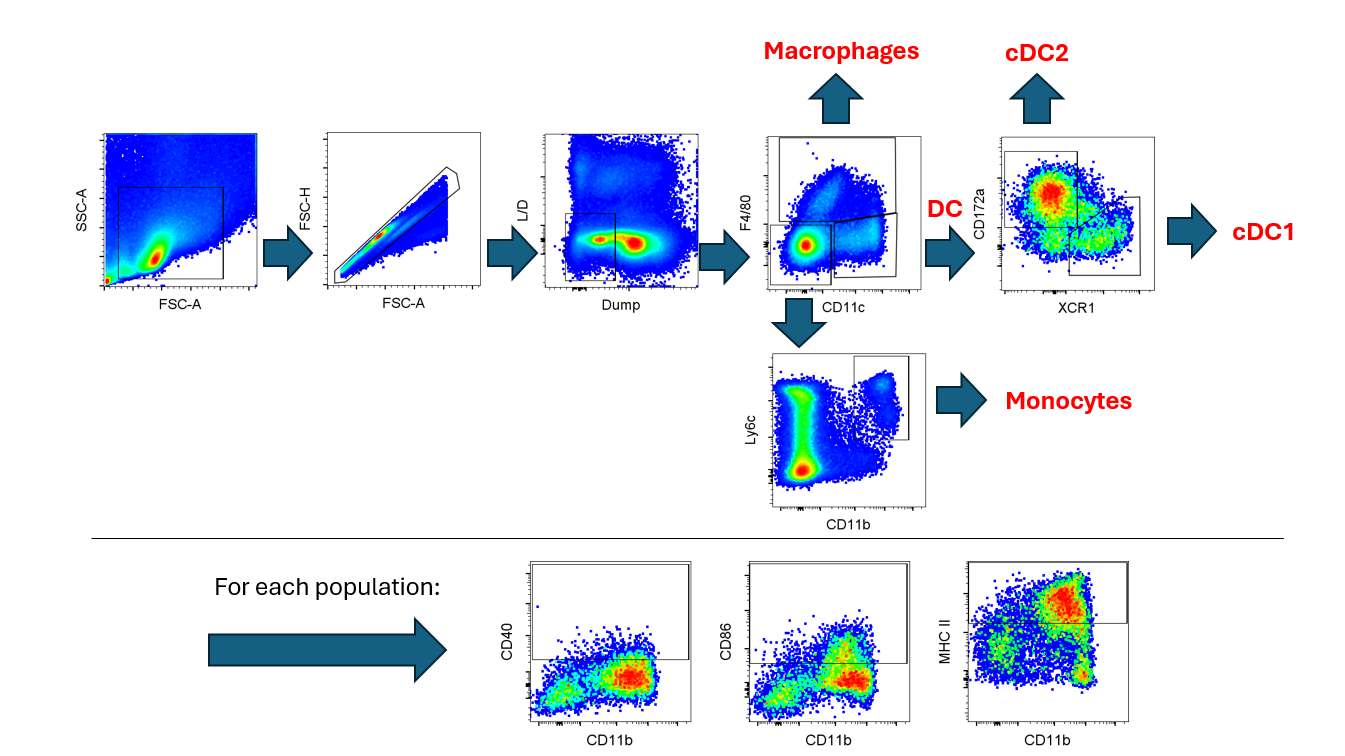

**Figure S8. Gating strategy for activation markers in APCs during cGAMP studies.**

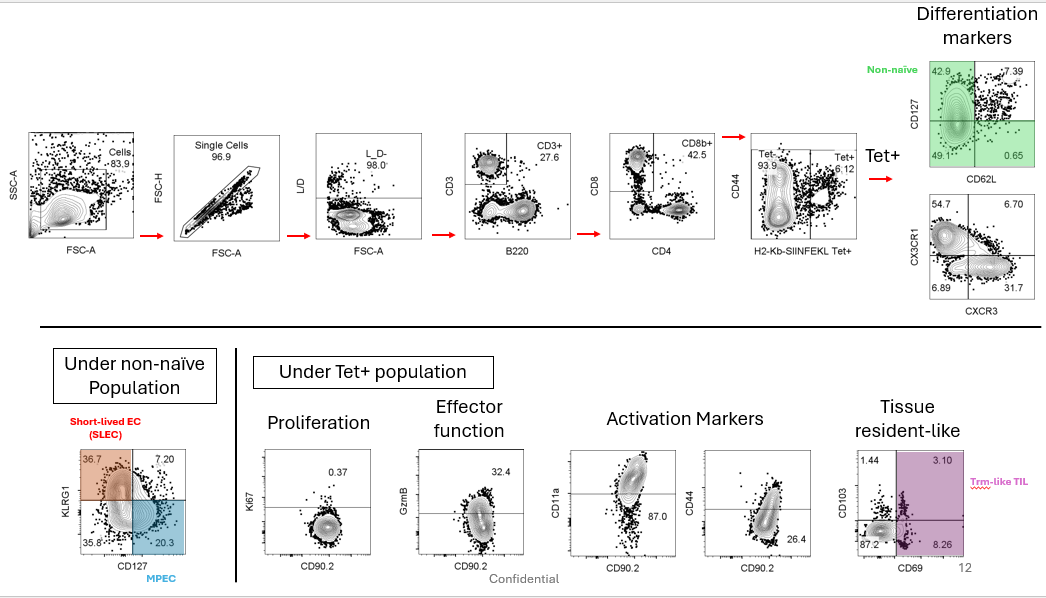

**Figure S9. Gating strategy for tetramer-positive CD8 T cells.**

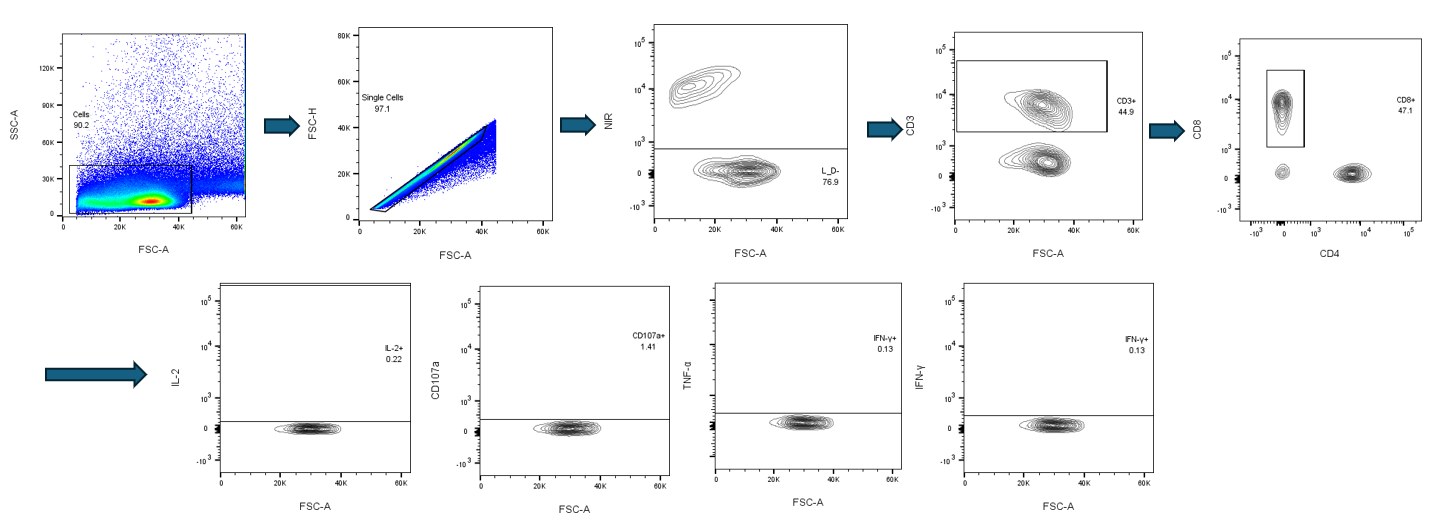

**Figure S10. Gating strategy for the polyfunctional study.**

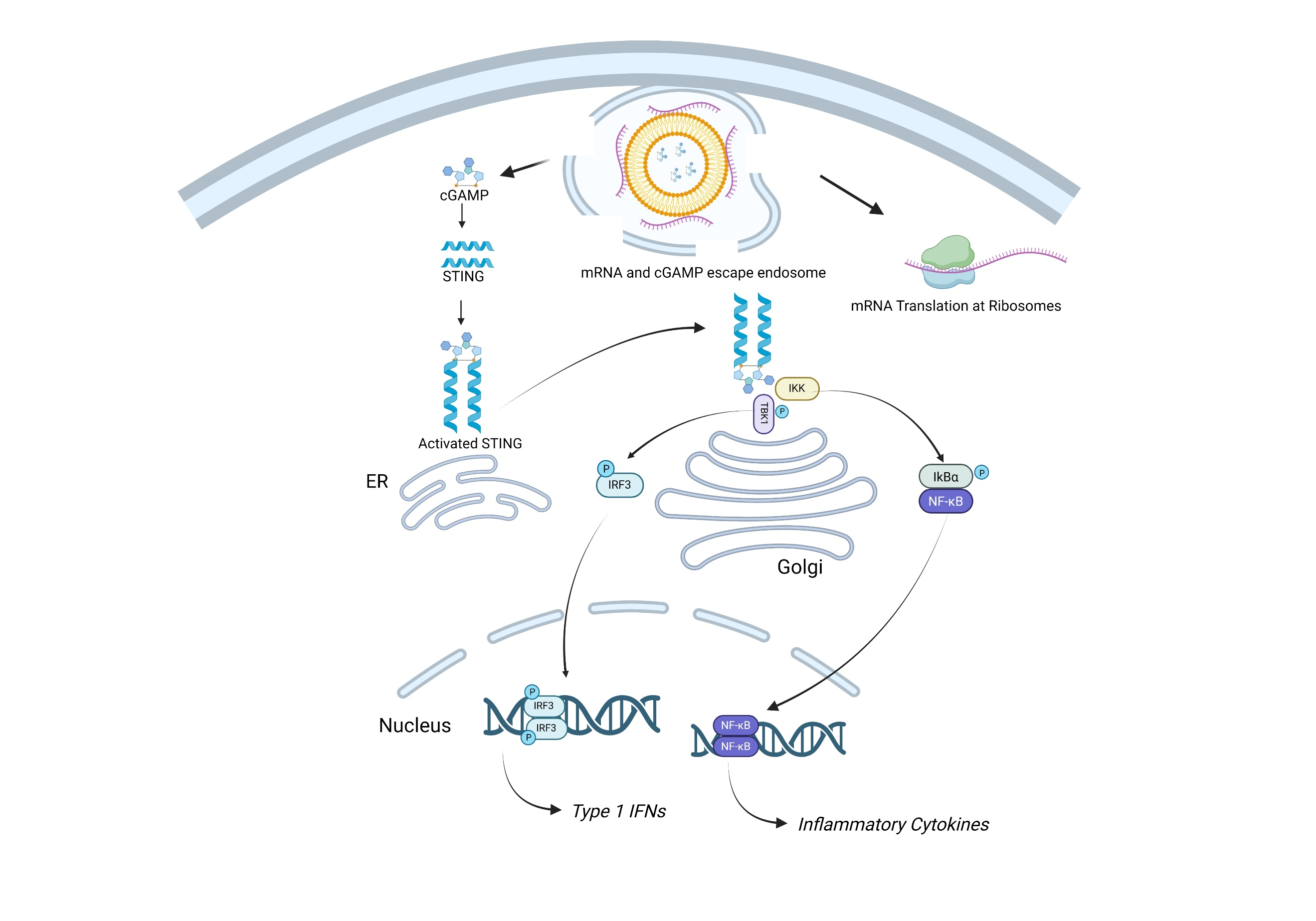

**Figure S12.** Flow chart of LPX mechanisms of action. LPXs biodistributed to the spleen following retrobiatal injection.  LPX mostly transfects Immature DCs. Once the mRNA escapes into the cell endosomes, translation occurs at the ribosomes. cGAMP binds with STING, activating at the ER. The activated STING translocate to the Golgi, where it recruits TBK1 and the IKK complex. TBK1 phosphorylates IRF3, which is transported into the nucleus and binds to interferon-stimulated response elements. This process primarily activates IFN-β.  IKK phosphorylates IKBa, releasing NF-KB, which translocate into the nucleus and induces the transcription of cytokines.

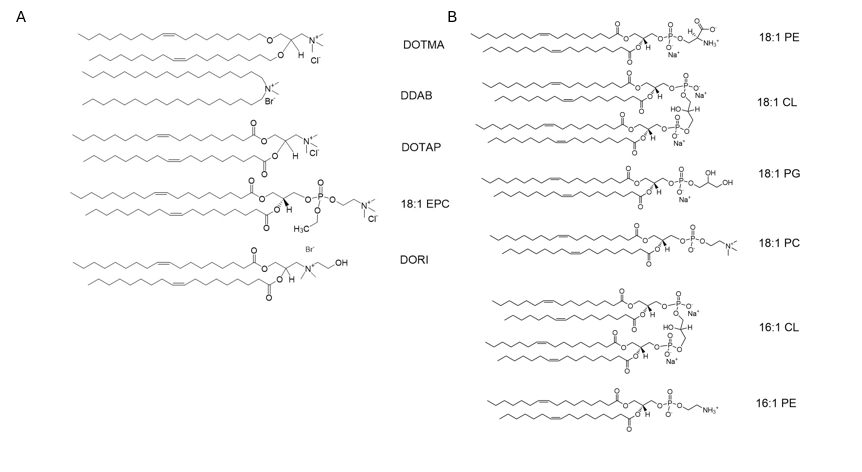

**Figure S13.** (A) Structure of commercial cationic lipids used and (B) structure of commercial phospholipids used.

**Supplementary Tables**

**Table S1.** Groups, lipid composition, mRNA, agonist, and number of animals used during the tumor study.

| **Group** | **Lipid composition** | **mRNA 1 (20 µg)** | **mRNA 2 (20 µg)** | **cGAMP (4 µg)** | ***n*** |
| --- | --- | --- | --- | --- | --- |
| 1 | DDAB:PS:DOPE | OVA | Luc (m1Ψ) | – | 6 |
| 2 | DDAB:PS:DOPE | OVA (m1Ψ) | Luc (m1Ψ) | – | 6 |
| 3 | DOTMA:DOPE | OVA (m1Ψ) | Luc (m1Ψ) | – | 6 |
| 4 | DDAB:PS:DOPE | OVA (m1Ψ) | IL-12 (m1Ψ) | – | 6 |
| 5 | DDAB:PS:DOPE | OVA (m1Ψ) | Luc (m1Ψ) | Yes | 6 |
| 6 | DDAB:PS:DOPE | OVA (m1Ψ) | IL-12 (m1Ψ) | Yes | 6 |
| 7 | DDAB:PS:DOPE | NA | NA | – | 4 |

**Table S2.** Groups, lipid composition, mRNA, agonist, and number of animals used during polyfunctional and tetramer staining studies.

| **Group** | **Lipid composition** | **mRNA 1 (20 µg)** | **mRNA 2 (20 µg)** | **cGAMP (4 µg)** | **Day 13 *n* (tetramer)** | **Day 20 *n* (tetramer)** | **Day 20 *n* (polyfunctional)** |
| --- | --- | --- | --- | --- | --- | --- | --- |
| 1 | DDAB:18:1 PS:DOPE | OVA | Luc (m1Ψ) | – | 5 | 6 | 6 |
| 2 | DDAB:18:1 PS:DOPE | OVA (m1Ψ) | Luc (m1Ψ) | – | 5 | 6 | 6 |
| 3 | DOTMA:DOPE | OVA (m1Ψ) | Luc (m1Ψ) | – | 5 | 6 | 6 |
| 4 | DDAB:18:1 PS:DOPE | OVA (m1Ψ) | IL-12 | – | 5 | 3 | 3 |
| 5 | DDAB:18:1 PS:DOPE | OVA (m1Ψ) | IL-12 (m1Ψ) | – | 5 | 6 | 6 |
| 6 | DDAB:18:1 PS:DOPE | OVA (m1Ψ) | Luc (m1Ψ) | Yes | 5 | 6 | 6 |
| 7 | DDAB:18:1 PS:DOPE | OVA (m1Ψ) | IL-12 (m1Ψ) | Yes | 5 | 6 | 5 |

**Table S3.** Antibodies used for intracellular cytokine staining.

| **Marker** | **Vendor** | **Cat. No.** |
| --- | --- | --- |
| CD3ε | BioLegend | 100351 |
| CD4 | BioLegend | 612761 |
| CD8a | BioLegend | 100725 |
| TNF-α | BD Biosciences | 570733 |
| IL-2 | BD Biosciences | 554429 |
| IFN-γ | BD Biosciences | 557998 |

**Table S4.** Antibodies used for tetramer staining studies.

| **Marker** | **Vendor** | **Cat. No.** |
| --- | --- | --- |
| CD8b | BioLegend | 126606 |
| Ki67 | BD Biosciences | 571325 |
| GzmB | BioLegend | 372204 |
| CD90.2 | BioLegend | 105320 |
| KLRG1 | BD Biosciences | 740279 |
| CD4 | BD Biosciences | 613006 |
| CD3 | BD Biosciences | 612803 |
| CD11a | BD Biosciences | 741919 |
| CXCR3 | BioLegend | 126529 |
| CD44 | BioLegend | 103044 |
| CD43 | BD Biosciences | 747726 |
| CD27 | BioLegend | 124233 |
| CD62L | BioLegend | 104445 |
| CX3CR1 | BioLegend | 149029 |
| H-2K^b^–SIINFEKL tetramer | NIH Tetramer Core | — |
| CD127 | BioLegend | 135015 |

**Table S5.** Groups, lipid composition, mRNA, agonist, and number of animals used during APC activation studies.

| **Group** | **Lipid composition** | **mRNA (40 µg)** | **cGAMP (4 µg)** | ***n*** |
| --- | --- | --- | --- | --- |
| 1 | DDAB:DOPE | Luc (m1Ψ) | – | 3 |
| 2 | DDAB:DOPE | Luc (m1Ψ) | Yes | 3 |
| 3 | DOTMA:DOPE | Luc (m1Ψ) | – | 3 |
| 4 | Naïve | NA | – | 3 |

**Table S6.** Antibodies used for APC activation studies.

| **Marker** | **Vendor** | **Cat. No.** |
| --- | --- | --- |
| CD40 | BioLegend | 124618 |
| CD19 | BioLegend | 115555 |
| MHCII | BioLegend | 107622 |
| XCR1 | BioLegend | 148220 |
| CD86 | BioLegend | 105008 |
| NK-1.1 | BioLegend | 108745 |
| CD172a | BioLegend | 144008 |
| CD3 | BioLegend | 100241 |
| CD11b | BioLegend | 101251 |
| F4/80 | BioLegend | 123141 |
| CD11c | BioLegend | 117310 |
| Ly-6C | BioLegend | 128036 |
| TER-119 | BD Biosciences | 740686 |

**Table S7.** Lipids and reagents used for liposome preparation.

| **Abbreviation** | **Chemical name** | **Supplier** | **Catalogue no.** | **Stock concentration** | **Solvent** |
| --- | --- | --- | --- | --- | --- |
| DOPE | 1,2-Dioleoyl-sn-glycero-3-phosphoethanolamine | Avanti Polar Lipids | 850725P | 20 mM (cationic lipid screen); 25 mM (phospholipid screen) | 100% ethanol |
| DOTMA | 1,2-Di-O-octadecenyl-3-trimethylammonium propane | BroadPharm | BP-25706 | 20 mM | 100% ethanol |
| DDAB | Dimethyldioctadecylammonium bromide | Avanti Polar Lipids | 890810P | 20 mM (cationic lipid screen); 40 mM (phospholipid screen) | 100% ethanol |
| DOTAP | 1,2-Dioleoyl-3-trimethylammonium-propane | Avanti Polar Lipids | 890890P | 20 mM | 100% ethanol |
| 18:1 EPC | 1,2-Dioleoyl-sn-glycero-3-ethylphosphocholine | Avanti Polar Lipids | 890704P | 20 mM | 100% ethanol |
| DORI | N-(2-Hydroxyethyl)-N,N-dimethyl-2,3-bis(oleoyloxy)propan-1-aminium bromide | Avanti Polar Lipids | 850549P | 20 mM | 100% ethanol |
| 18:1 PC | 1,2-Dioleoyl-sn-glycero-3-phosphocholine | Avanti Polar Lipids | 850375P | 5 mM | 100% ethanol |
| 16:1 PE | 1,2-Dipalmitoleoyl-sn-glycero-3-phosphoethanolamine | Avanti Polar Lipids | 850706P | 5 mM | 100% ethanol |
| 18:1 Cardiolipin | 1′,3′-Bis[1,2-dioleoyl-sn-glycero-3-phospho]-glycerol | Avanti Polar Lipids | 710335P | 5 mM | 100% ethanol |
| 16:1 Cardiolipin | 1′,3′-Bis[1,2-dipalmitoleoyl-sn-glycero-3-phospho]-glycerol | Avanti Polar Lipids | 710339 | 5 mM | 100% ethanol |
| 18:1 PS | 1,2-Dioleoyl-sn-glycero-3-phospho-L-serine | Anatrace | D718 | 20 mM | >95% ethanol with 2 equivalents HCl per µmol |
| 18:1 PG | 1,2-Dioleoyl-sn-glycero-3-phospho-(1′-rac-glycerol) | Avanti Polar Lipids | 840475 | 20 mM | >95% ethanol with 2 equivalents HCl per µmol |
| 2′3′-cGAMP | 2′3′-Cyclic guanosine monophosphate–adenosine monophosphate | MilliporeSigma | 5.31889.0001 | 0.323 mg mL⁻¹ | 25 mM sodium acetate, pH 4.00 |
